# A mouse model reveals new roles of Rasa1 in the liver

**DOI:** 10.64898/2026.12.17.774623

**Authors:** Raquel Sánchez-Baltasar, Raúl Mateo-Gallego, Angustias Page, Pablo Nevado, Ana Bravo, M. Llanos Casanova, Ángel Ramírez, Manuel Navarro

**Affiliations:** Molecular and Translational Oncology Division, Centro de Investigaciones Energéticas, Medioambientales y Tecnológicas (CIEMAT), Madrid, Spain; Instituto de Investigación Sanitaria Hospital 12 de Octubre (imas12), Madrid, Spain; Centro de Investigación Biomédica en Red de Cáncer (CIBERONC), Madrid, Spain; Professor of Veterinary Pathology (retired). Department of Anatomy, Animal Production and Veterinary Clinical Sciences, Faculty of Veterinary Medicine, University of Santiago de Compostela, Lugo, Spain; Service of Microbiology, Hospital Universitario Severo Ochoa, Leganés, Spain; Department of Energy, Centro de Investigaciones Energéticas, Medioambientales y Tecnológicas (CIEMAT), Madrid, Spain

## Abstract

Loss-of-function mutations in *RASA1*, encoding the RasGAP protein RASA1, cause capillary malformation-arteriovenous malformation syndrome (CM-AVM1) in humans, yet existing mouse models either die embryonically or require conditional somatic deletion, limiting their utility for studying progressive vascular disease. Here we describe the generation and characterization of the L33 allele, a hypomorphic *Rasa1* allele generated by CRISPR/Cas9 deletion of the canonical ATG that produces a near-full-length, functional Rasa1 protein, potentially initiated at a downstream CUG codon, resulting in weak but detectable expression of *Rasa1*. This residual expression is sufficient for postnatal survival, allowing us to establish a complete allelic series (WT, WT/L33, WT/null, L33/L33, L33/null) that reveals a *Rasa1* dosage threshold: heterozygous WT/L33 animals are phenotypically normal, homozygous L33/L33 mice are viable but display reduced birth rate, shortened lifespan, and progressive vasculopathy. In contrast, L33/null animals die embryonically with a syndrome resembling non-immune hydrops fetalis. In adult homozygous L33/L33 mice, the liver is the primary affected organ, showing disorganized portal units, expansion of blood and lymphatic vessels, bile duct proliferation, and perivascular collagen deposition reminiscent of the vascular malformations seen in CM-AVM1 patients. Transcriptomic and immunohistochemical analyses establish that these changes are endothelial-specific, with no evidence of hepatocyte dysfunction or hepatic stellate cell activation despite a superficially fibrotic transcriptomic signature. ERK phosphorylation is restricted to endothelial cells and shows variable penetrance, mirroring the morphological phenotype. Additionally, L33/L33 mice develop cardiac microvascular lesions with platelet plugs, likely secondary to aberrant collagen deposition. Together, these findings establish L33 mice as a model for investigating the consequences of partial RASA1 deficiency, genotype-dependent vascular pathology and the progression of RASA1-associated vascular disease, providing a platform for future studies exploring therapeutic strategies for this condition.

## Introduction

Capillary malformation–arteriovenous malformation (CM-AVM) is an inherited autosomal-dominant vascular disorder caused by heterozygous germline mutations in RASA1 with subsequent somatic second-hit events. Clinically, CM-AVM presents with cutaneous capillary malformations and, in approximately one-third of patients, fast-flow arteriovenous shunts that carry a high risk of haemorrhages and cardiac dysfunction (1, 2).

Approximately 70% of CM-AVM cases have a mutation in RASA1 (3). RASA1 encodes p120 Ras GTPase-activating protein (RasGAP), a negative regulator of RAS signaling. Loss of RASA1 function leads to aberrant activation of RAS/MAPK and PI3K/AKT pathways. There is no hot spot for RASA1 mutations in patients, and most of the mutations characterized are predicted to result in premature stop codons that lead to Rasa1 RNA loss mediated by nonsense-mediated decay. The current model of CM-AVM posits a second-hit mutation of the wildtype allele during development of endothelial cells, resulting in total loss of Rasa1 in these cells (1, 4). Another gene, EPHB4, is responsible for the rest of CM-AVM cases (5). The phenotypes in patients with mutations in Rasa1 (CM-AVM1) or EPHB4 (CM-AVM2) are extremely similar, and both molecules participate in the Ras pathway and physically interact through the RASA1 SH2 domains (6). Although the mechanisms by which the disease progresses are not totally known, they seem to involve recruitment of Rasa1 to the membrane (7, 8) and result in collagen overproduction or misfolding (6, 9). Remarkably, a mouse model bearing a Rasa1 R780Q mutation, which abolishes RasGAP catalytic activity, phenocopies the null Rasa1 mutant (10), confirming that the Ras-inhibitory function of RASA1 is indispensable. Interestingly, mutations in Rasa1 seem to affect specially to endothelial cells (4).

Several mouse models with mutations in Rasa1 have been developed. Deletion models invariably cause the death of the animal around E9.5 due to impaired angiogenesis (10–12), and this fact is in agreement with the lack of homozygous mutations reported in man. Postnatal, inducible Rasa1 loss in adult mice produces lymphatic hyperplasia and leakage without spontaneous blood-vessel malformations, which is attributed to the fact that Rasa1 was intact during embryonic vascular development (13). This is a phenotype different to the vascular arteriovenous malformations that are present in the human patients (14), although in some of these patients, lymphatic affectation has been described (15). This different outcome may be due to differences in the timing of alterations: while mouse models eliminate both alleles of Rasa1 either before implantation or late in the development, after vascular development is complete, human CM-AVM is thought to require germline RASA1 haploinsufficiency plus somatic “second hit” loss in a subset of vascular cells, that may occur in utero, producing focal lesions that are often present at birth (13). In any case, endothelial cells seem to be exquisitely sensitive to Rasa1 loss during vasculogenesis, angiogenesis and lymphangiogenesis (Chen 2019), and the current murine models are difficult to apply to the study of vascular problems in CM-AVM.

In this work, we have engineered a novel mouse model harboring a partial deletion of Rasa1 that permits postnatal survival and allows for the first time the observation of arteriovenous malformations, comparable to those occurring in human CM-AVM patients. We describe the generation, characterization and blood and lymphatic vascular phenotyping of this model, which may be useful as a platform for dissection of CM-AVM pathogenesis and to assess targeted therapeutic interventions. Interestingly, our model reveals the presence of vascular alterations in the liver, which have been previously sporadically observed in human CM-AVM (16) but never considered in detail.

## Results

### 1. Generation of an N-terminal truncated Rasa1 allele by CRISPR/Cas9 edition of mice

We generated Rasa1 edited mice by zygote electroporation of CRISPR/Cas9 components, using guides specifically designed to eliminate the ATG in the first exon of Rasa1 (Fig. 1A). Several studies, including ours, have shown before that lack of Rasa1 is lethal embryonary (11, 12, 17). In spite of that, we obtained and could breed two different lines of viable edited animals (L33 and L31). We confirmed that these animals harbored the proper deletion (62 bp in L33 and 93 bp in L31) by PCR and sequencing of the genomic DNA (fig. 1A, B). DNA PCR and RT-qPCR of these animals using primers from the deleted and non-deleted regions of the gene confirmed that in spite of harboring a deletion in the ATG, the expression of the Rasa1 gene mRNA was not significantly altered (Fig. 1C). Protein analysis by western blot of animals homozygous for the ATG deletion using three different antibodies showed no evidence of Rasa1 protein, except for the presence of a faint band of a slightly lesser size (Fig. 1D and supplementary figure 1), that was detected both in WT and edited animals. A possible interpretation is that this band corresponds to a protein starting downstream of the canonical ATG. The next ATG in the mRNA of Rasa1 is located at Met 226 in exon 3 (Figure 1A, below) and translation from this alternative start codon would result in a protein of approximately 94 kDa, rather than the 120 kDa wild-type Rasa1. To assess this possibility, we built a Δ226-Rasa1 construct and overexpressed it in 293T cells, as well as WT Rasa1 or a Rasa1 shRNA for antibody validation. On western blots, the Δ226 band was detected at its expected size in transfected cells but not in mouse tissue, effectively ruling out that the faint band observed in WT and edited mice could be this form (Suppl. Figure 1). RNAseq and RACE analysis also ruled out the presence of alternatively spliced forms of exon 1 (not shown).

**Figure 1.**
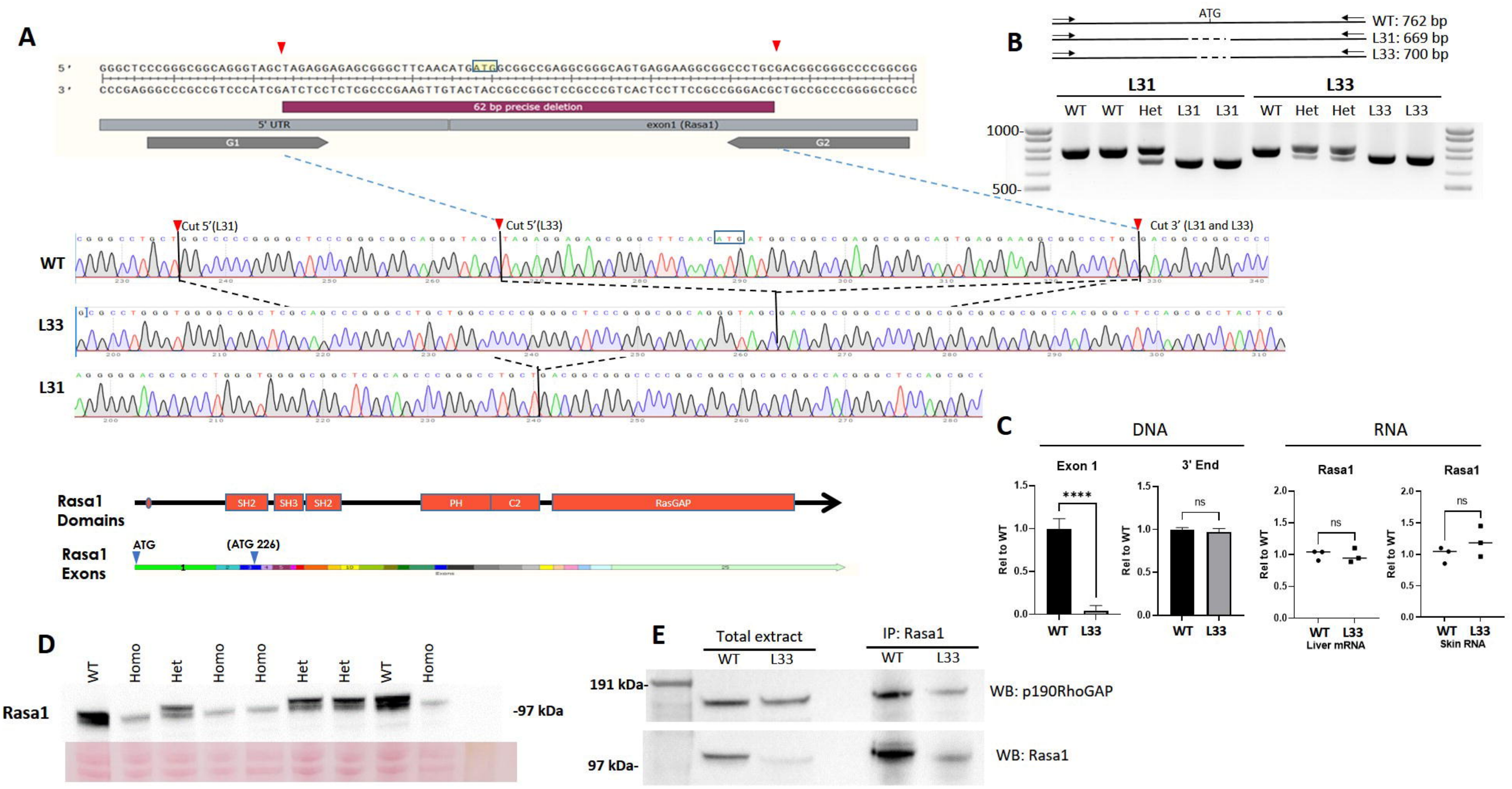
Generation of a Rasa1 deleted mouse by CRISPR/Cas9 edition. **A)** Strategy for deletion of the ATG of Rasa1 in exon1. The gRNAs are indicated in dark grey, and red arrowheads indicate the Cas9 cutting sites. Sequences of the region targeted for deletion in WT and homozygous L33 and L31 animals are shown in the middle, the cut sites and ATG are indicated. Below, the functional domains and exons of murine Rasa1 are indicated, including the Met226 putative ATG. **B)** Amplification by PCR of a DNA region of exon1 of Rasa1 containing the translational start in mice WT, homozygous or heterozygous for Rasa1 in L31 and L33 lines. **C)** Amplification by qPCR of genomic DNA from regions containing the ATG 1 (targeted for deletion) or the 3’-end of the Rasa1 gene (as a control), and by RT-qPCR of RNA from WT and homozygous adult animals in two different tissues, liver and skin. **D**) WB showing lack of Rasa1 (upper band) in liver extract from homozygous L33 mice and reduced amount in heterozygous mice. Note the presence in all lanes of a lower, less intense band. The antibody used is B4F8, similar results using other antibodies are shown in supplementary figure 1. Lower panel, Ponceau staining of the membrane. **E**) Immunoprecipitation analysis showing functionality of Rasa1 in L33 mice. Brain extracts from WT and L33 mice were immunoprecipitated with Rasa1 antibody, and these immunoprecipitates were probed with p190RhoGAP or Rasa1 antibodies (right lanes). Loading controls are shown on the left.

One of the best-characterized proteins that binds to Rasa1 is p190RhoGAP. This binding is mediated by the SH2 domains of Rasa1 (18); we checked this Rasa1/p190RhoGAP interaction to test the presence and functionality of a hypothetical shortened Rasa1 protein. Immunoprecipitation of Rasa1 from L33 mice resulted in the presence of a band, demonstrating that in absence of full length Rasa1 protein, the low-weight band found in western blots is able to bind p190RhoGAP, although with less intensity than the WT form (Fig. 1E). All data considered, the most plausible explanation is that upon deletion of the ATG sequence, translation of the Rasa1 RNA is started in a non-ATG downstream codon, although with low efficiency, and this diminished amount of protein is enough to allow survival of the animals.

### 2. Rasa1 L33 mice are viable, but have increased lethality (pre- and post-birth) and lymphatic defects

Heterozygous L31 and L33 animals were indistinguishable from WT mice in their physical appearance, development and lifespan (Fig. 2A-C). Homozygous L33 mice were viable, grew normally and did not show evident defects at first sight, although they were born at almost half the expected rate (Fig 2A). In spite of their apparent normality, these homozygous L33 mice had a greatly reduced median survival compared to WT animals (Fig. 2C). L31 mice behaved similarly, although they are not depicted here. Loss of Rasa1 did not result in a generalized increase in the phosphorylation of ERK or AKT in any of these mouse lines, as checked by WB analysis of tail biopsies, suggesting that the absence of Rasa1 does not affect general activation of ERK or AKT pathways (Fig 2D).

**Figure 2.**
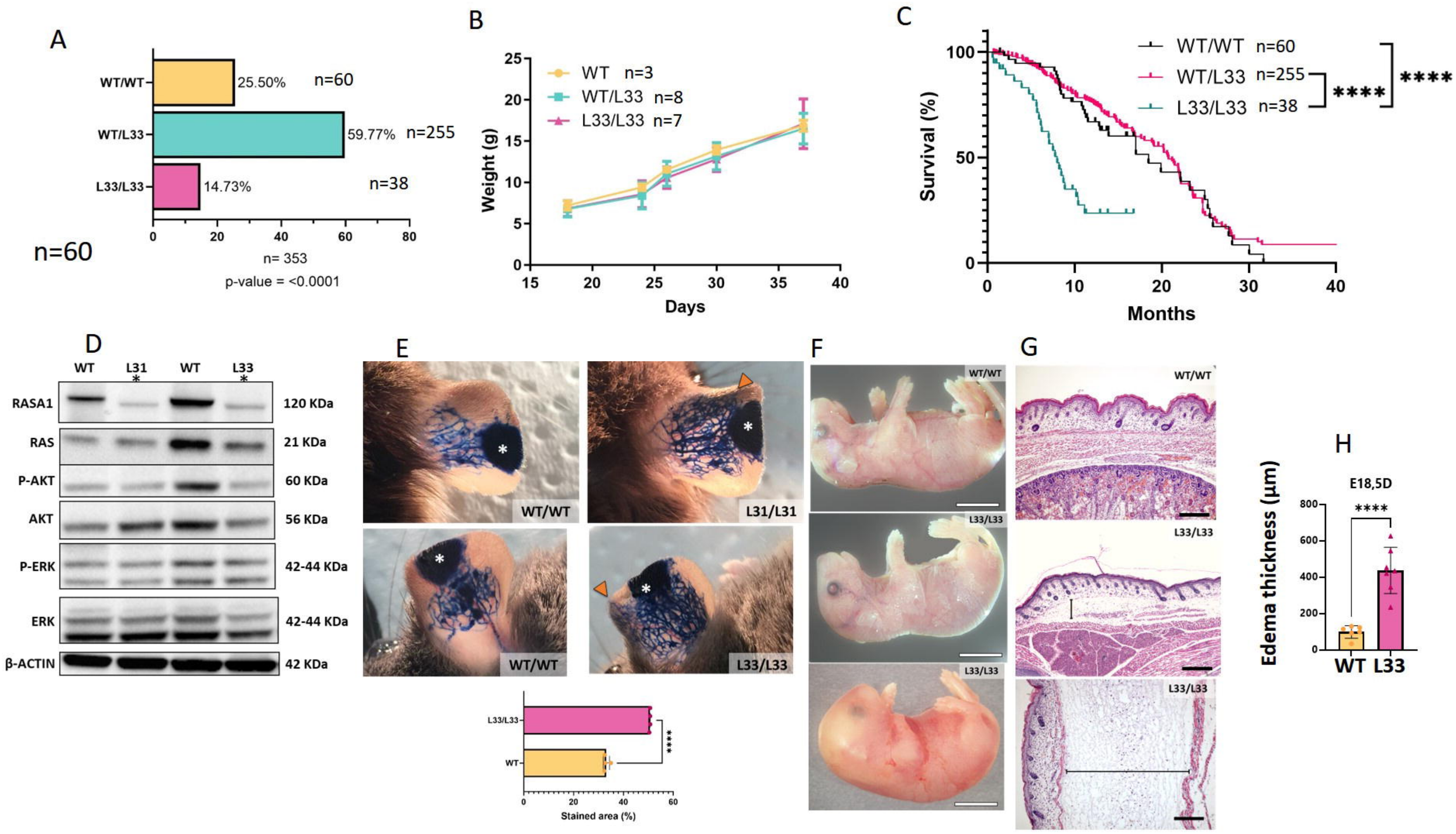
Rasa1 deleted mice are viable but have lymphatic defects. **A)** Percentage of genotypes among animals produced by crosses between WT/L33 heterozygous parents. Mice were counted ten days after birth. The difference is statistically significant (chi-square test; p < 0.0001). **B)** No differences in weight between L33 and WT young mice were observed. The number of animals counted for each genotype is indicated. **C)** Kaplan-Meyer survival of L33 mice. The number of animals for each genotype is indicated. **D)** Western Blot showing the expression of Rasa1 and related proteins in tail biopsies of adult mice. **E)** Functional assay of Evans blue dye distribution in the lymphatic vessels of the ears of animals from lines L31, L33 and WT. The injection site is indicated with an asterisk (*). Observe the abnormal distal flow in L31 and L33 mice (orange arrowheads). The percentage of ear area stained with Evans blue dye is indicated. (****) p < 0.0001 (t-Test). **F)** E18.5D embryos of WT (above) and L33/L33 genotypes, both without (middle) and with anasarca (bottom). Bar: 1 cm. **G)** HE staining of the back skin of E18.5D embryos, either WT (upper) or L33/L33, with mild (middle) or strong (lower) phenotypes. Note the slight subcutaneous edema in the dermis of “mild” L33/L33 mice (middle) and the massive edema in the “strong” mouse below (bars). The lower picture is turned 90° to fit. Bar: 100 µm. **H**) quantification of the edema in mice with mild phenotype. Maximal distances between basal membrane in the epidermis and muscular layer were measured. n=6 animals/genotype, pval<0.001 (t-Test). Note that the animal with strong phenotype is not included here.

Post-natal knock out of Rasa1 in mice causes defects in lymph valves, resulting in extensive lymphatic vessel dilatation, hyperplasia and leakage defects, due to defects in valve formation (4, 13). We assayed the functionality of lymphatic vessels in Rasa1 mutant mice using the Evans’ blue permeability test. Subcutaneous injection of Evan´s blue in the ear resulted in a wider distribution of the dye in homozygous animals of both lines (L31 and L33), but also in a lack of directionality of the staining, that is, while the dye flow in WT mice ears was directed towards the body, in L31 and L33 homozygous mice there was a return of the stain towards the outer part of the ear (Fig. 2E). These findings indicate a loss of functionality in lymph vessels, most probably due to a lack of function of the valves that block the return of the lymph, which is in agreement with the defects found in Rasa1 KO mice (13). The malfunction in the lymph vessels strongly indicates that although viable, these mice have alterations in the Rasa1 pathways. Interestingly, we never observed chylothorax in these mice. Given that both mouse lines behaved identically, from now on only the results from the L33 line will be shown.

Although L33 mice seem phenotypically normal, they are born at a lower frequency than expected. In order to find the cause of the underrepresentation of homozygous L33 newborn mice, we studied E18.5 embryos. Macroscopically, 9 out of 10 homozygous embryos looked normal, but one showed a severe anasarca (Fig. 2F). We performed a histopathology study of this animal, together with other 6 WT and 6 homozygous E18.5 embryos (all macroscopically normal) and found that all the homozygous embryos were affected by subcutaneous edema in diverse grades (Fig. 2G, H). All other organs looked macroscopically normal in homozygous embryos, except in the embryo with anasarca, which showed a non-functional heart with thick walls and depleted of blood, together with dilatation and vascular congestion of the epicardium. The embryo with anasarca also showed massive hepatocyte necrosis, infiltration of inflammatory cells, edema and haemorrhage in the liver (supplementary figure S2). From these results we hypothesize that the reduced number of L33 homozygous mice born alive may be due to a different penetrance of the phenotype, with the most severely affected embryos dying in utero before reaching the E18.5 developmental stage.

### 3. Hemizygous L33-Rasa1 mice are not viable

Our findings suggest that L33 Rasa1 homozygous animals suffer alterations of variable penetrance that sometimes lead to death at the embryonic state. We reasoned that a further reduction in the amount of the L33 Rasa1 allele in the embryo could intensify the phenotype. To this end, we crossed L33 Rasa1 mice with heterozygous animals from L38a, another line of Rasa1-deleted mice that we also generated using CRISPR-Cas9 technologies. These L38a mice carry a Rasa1 allele with a frameshift mutation that effectively acts as a null allele, and thus they are not viable in homozygosis (12). After several crosses, we failed to obtain L33/null pups (L33/L38a; not shown), indicating that a single copy of the L33 Rasa1 allele is not enough for survival. However, we could collect embryos at E14.5D and E18.5D. At E18.5D, L33/null embryos were dead and could not be studied in detail but displayed an evident and generalized edema of different intensities (Fig. 3A). At E14.5, hemizygous L33/null embryos showed reduced vascularization and occasional haemorrhagic foci in the skin (Fig. 3B). Again, a pronounced skin edema with loosened and expanded myxoid subcutaneous tissue was observed (Fig 3C, D), as well as highly dilated dermal lymphatic vessels, as seen with Lyve1 (a cell-surface receptor mainly expressed by lymphatic endothelial cells) staining (Fig. 3E). Heterozygous WT/L33 Rasa1 or WT/null E14.5 embryos were indistinguishable from WT by macroscopic and histological analysis (not shown).

**Figure 3.**
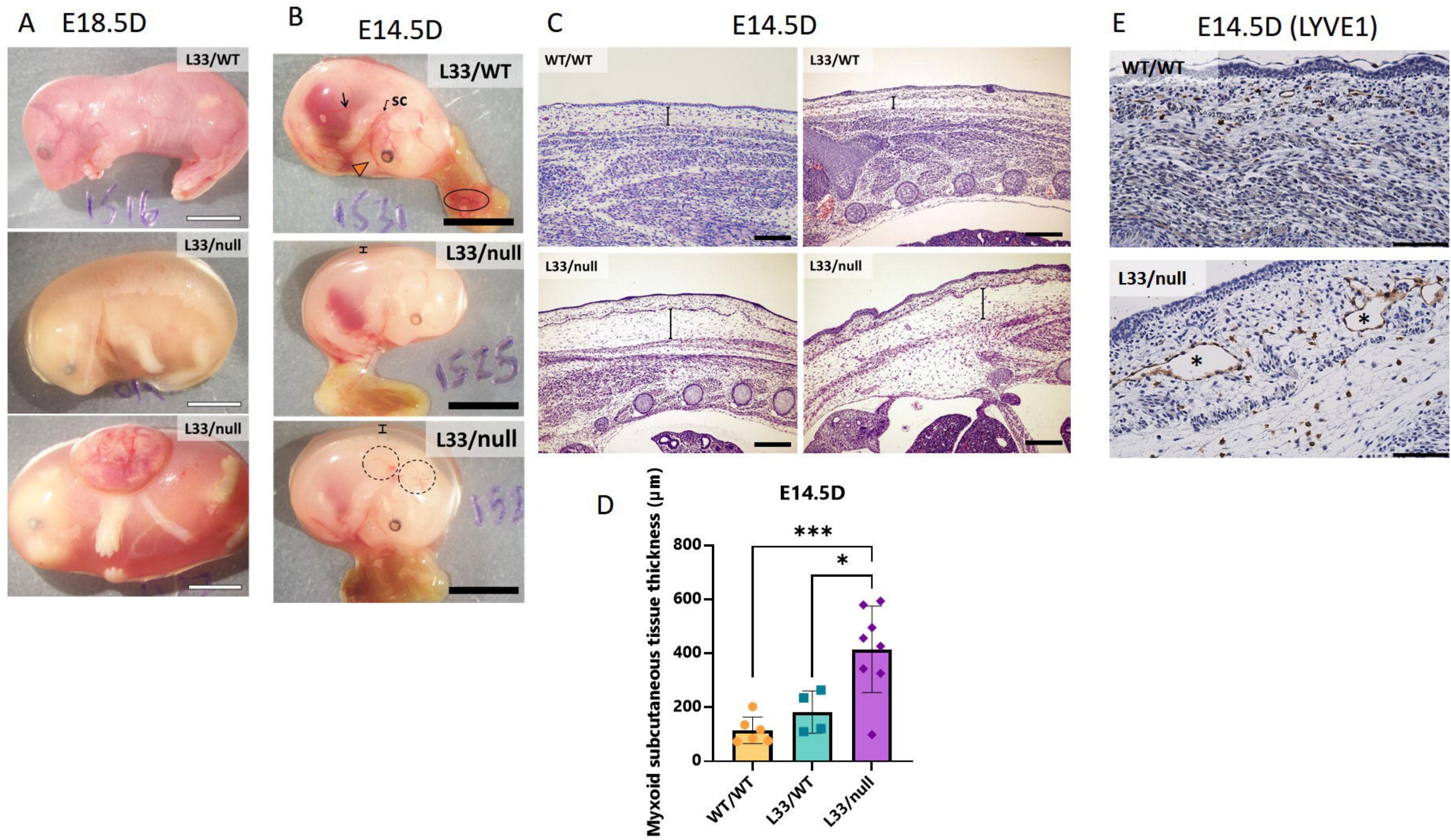
Hemizygous L33-Rasa1 mice are not viable. **A)** Images of E18.5D embryos from crosses between the L33 and L38a (null) lines. Above: embryo with genotype L33/WT showing a normal appearance, identical to wild-type embryos at the same developmental stage, in contrast to embryos with the L33/null genotype (below). Two different L33/null embryos are shown, spanning from strong edema (middle) to the most frequent phenotype, a bloody fluid-filled amnios and foetal massive anasarca with signs of advanced autolysis (bottom). Bar: 1 cm**. B)** Images of E14.5D embryos from the L33/null line. (Above) Embryos with WT/WT or L33/WT genotypes show normal vascularization, with clear visualization of the subclavian artery (sc), caudal aorta (arrow), internal jugular vein (orange arrowhead) and their branches, as well as placental arteries and veins (ellipse). (Below) Embryos with the L33/null genotype exhibit reduced vascular visibility through the skin, both in embryos and placentas. Variable degrees of dorsal edema (brackets) and focal haemorrhages (dashed circles) are observed. Bar: 1 cm. **C**) Hematoxylin–eosin staining of dorsolumbar skin from E14.5D embryos of the WT and L33/null lines. Note the variable degree of subcutaneous edema (brackets) in embryos of the L33/null genotype that provokes separation between dermis and hypodermis. Bar: 100 µm. **D**), Quantification of thickness of myxoid tissue as measured in 4C. N=6 (WT), 4 (WT/L33) and 8 (L33/null). (*) p<0,05; (***) p<0,001 (t-Test). **E)** Lyve1 staining of dorsolumbar skin from E14.5D embryos of WT (above) and L33/null (below) mice. Note large dilated dermal lymph vessels in L33/null skins (asterisks). Bar: 10 µm.

At this point, we had available a complete set of animals with different combinations of Rasa1 alleles (WT/WT, WT/L33, WT/null, L33/L33, L33/null) that translate into different levels of expression of Rasa1 and different embryonic or adult lifespans. This gradation allowed us to comprehensively analyze the consequences of Rasa1 loss.

### 4. L33-Rasa1 mice suffer liver alterations

E14.5D L33/null hemizygous embryos exhibited significant alterations in the liver, which presented dilated sinusoids, mostly in the subcapsular regions, which were devoid of blood, and frequently showed necrotic areas with lysis of hepatocytes (Fig. 4A-D). On the contrary, livers in L33/WT siblings were histologically normal. Apoptosis of hepatocytes was detected in the livers of all L33/null embryos, but not in controls (Fig. 4E-F). Given the extent of the damage, this is probably the cause of the death of these hemizygous animals.

**Figure 4.**
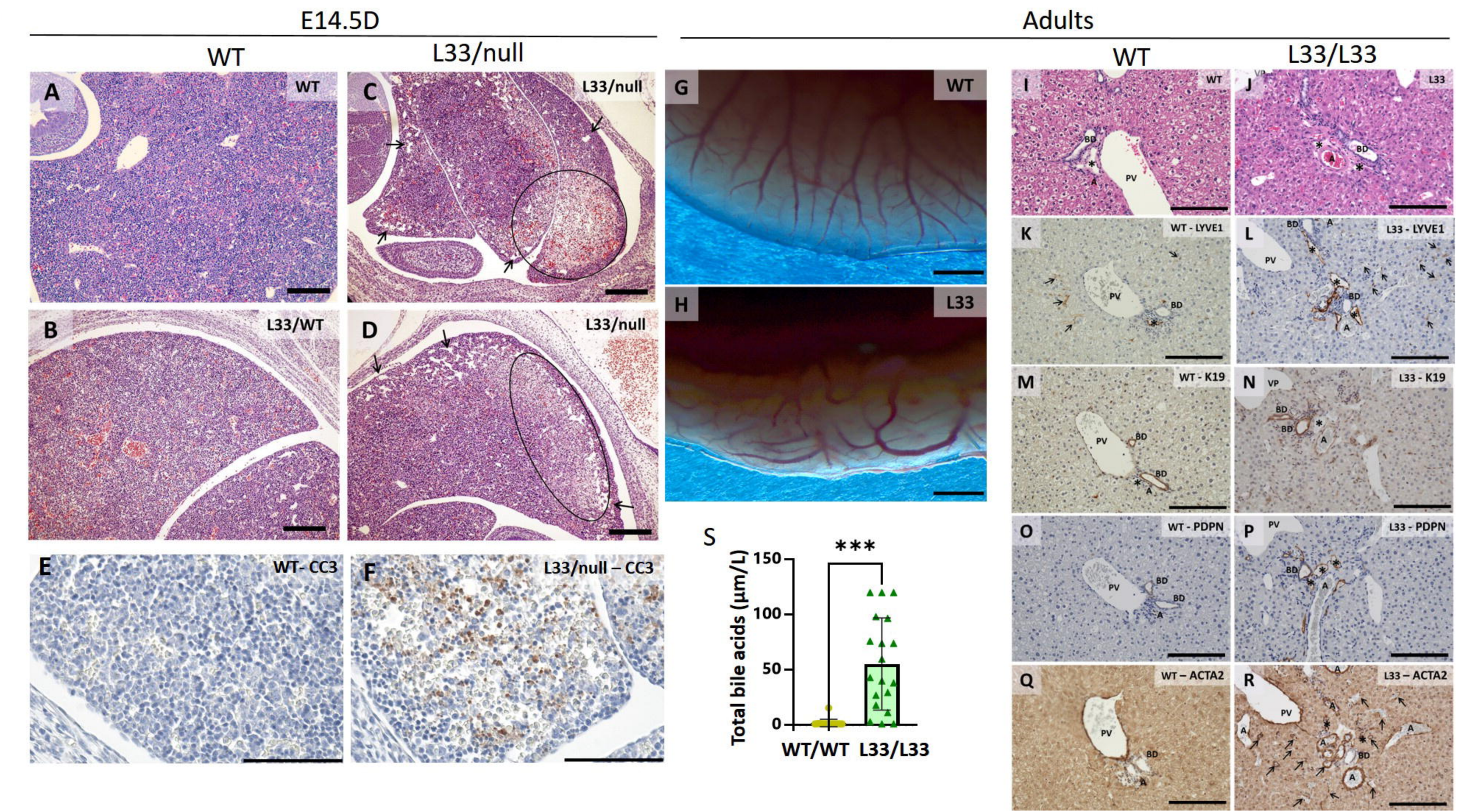
L33 mice have a hepatic phenotype that resembles CM-AVM. **(A-D):** Hematoxylin–eosin staining of livers from WT/WT (A), WT/null (B) and L33/null (C, D) E14.5D embryos. Representative images are shown. Dilated sinusoids, often devoid of blood (arrows), along with extense areas of necrosis (ellipses) are observed in livers of L33/null embryos. Bar: 100 µm. **(E-F)**: Apoptosis in L33/null E14.4D livers (F) but not in WT (E). Immunostaining using cleaved caspase 3 (CC3) antibody. Bar: 100 µm. **(G-H)**. Representative images of livers from 1-year-old adult WT (G) and L33 (H) animals, showing thickened, tortuous vessels that occasionally form arches in L33 mice. Bar: 1 mm. **(I-R)**. Representative histopathological images of livers from 1-year-old L33 line animals. In all images, PV denotes Portal Vein, A: artery, BD: bile duct, Asterisk: Lymph vessel. Bar: 100 µm. (I) H&E stain of wild-type liver. A portal triad is evident, comprising a branch of the portal vein, a branch of the hepatic artery, a bile duct and lymphatic vessels. (J) H&E stain of a L33/L33 liver, showing marked structural disorganization of the portal triad and disorganisation of the radial confluence of hepatocyte columns and sinusoids around the portal triad. (K-L) Wild-type (K) and L33/L33 (L) livers immunolabeled for LYVE1, staining lymphatic endothelia (asterisks) and sinusoids (arrows). Observe the increased number of lymphatic vessels sections in L33/L33 liver, because of its distorted, sinuous course, that are more dilated than those in wild-type livers. (M-N) Wild-type (M) and L33/L33 (N) livers immunolabeled for cytokeratin-19 (K19), A marker of bile ducts. Observe in N the dilated biliary ducts within the portal triad. (O-P) Wild-type (O) and L33/L33 (P) livers immunolabeled for Podoplanin (PDPN), delineating lymphatic vessels (asterisks) and bile ductules (BD), confirming the increase in lymphatic vessels sections in L33/L33 seen in L. (Q-R) Wild-type (Q) and L33/L33 (R) livers immunolabeled for Smooth muscle actin alpha (ACTA2), indicating arteries and small vessels (arrows). Note the increase in arteries and small vessels sections and its distorted, dilated course in L33/L33 (R). **S)** Total Bile Acids (TBA) detected in peripheral blood of WT and L33 homozygous mice. (***) p<0,001 (t-Test, n: 15 each genotype).

We then proceeded to study the livers in L33 homozygous adult animals. Interestingly, all of the 1-year-old L33 Rasa1 homozygous animals tested presented alterations in the liver. Macroscopically, they were evident as dilated and disorganized vessels, which formed arches towards the inside, instead of the straight-chain branched organization that is characteristic of WT livers (Fig. 4G-H). Histologically, the basic structure of the liver is the hepatic lobule. In each corner of the lobule resides a portal triad, composed of a bile duct (K19+ and Pdpn+), a branch of the portal vein and the hepatic artery (both Sma+), with blood flowing from the portal veins and arteries through the hepatic sinusoids (Lyve1+) towards the central vein. There are also lymphatic vessels (Lyve1+ and Pdpn+). Immunohistochemistry using these markers revealed that homozygous L33/L33 animals suffered strong disorganization of portal units, with a significant increase in sections of blood and lymph vessels, as a consequence of its distorted, sinuous profile derived from the abnormal muscularization of its wall, associated to a variable degree of dilatation, observed also in the bile ductules (Fig. 4I-R), while centrolobular areas were normal. This disordered architecture and abnormal muscularization of blood vessels are reminiscent of the findings seen in cutaneous samples of human CM-AVM (14).

The structural alterations that we found in the liver may have consequences in the hepatic function, and biochemical analysis of blood parameters revealed a significant increase of total bile acids (TBA) in L33 Rasa1 homozygous animals (Fig. 4S). These differences in TBA were found in most animals assayed, irrespective of their age (2 to 12 months). Bile acids are produced by hepatocytes and secreted to the intestine, where they are collected, returned to the liver, recycled and secreted again to the duodenum (enterohepatic circulation). Their presence in peripheral blood suggests either leakage of the lymphatic system in the liver or duodenum, or hepatic malfunction. However, the rest of parameters in blood were perfectly normal (not shown), indicating that hepatocytes work correctly and so they are not affected by the L33 allele.

Given the role of Rasa1 as a negative regulator of the Ras pathway, we performed western blot analysis of the main pathways downstream of Ras in livers of adult WT and L33/L33 mice. Results showed that there were no significant changes in activation of molecules downstream of Ras. However, phosphorylation of ERK occurred in approximately half of the adult livers (Fig. 5A), suggesting variable penetrance of the phenotype. To determine if this could be the cause of the observed lethality, we repeated the analyzed in livers from L33/L33 and L33/null embryos. Similar to what happens in adults, embryonic homozygous L33 livers displayed often but not always an increase in ERK phosphorylation (supplementary figure S3), while other molecules downstream of Ras were not affected. IHC assays demonstrated that only endothelial cells underwent ERK phosphorylation in adult livers (Fig. 5B), suggesting that, as occurs in lymph vessels (13) endothelial cells are the only cells affected by Rasa1 loss. Other molecules downstream of Ras, such as S6 (Fig. 5C) or AKT (not shown) were not affected. Interestingly, in embryonic L33/null livers, where blood and lymphatic vessels are still in the process of formation (19), P-ERK was detected mainly in the damaged regions (Fig. 5B, below), suggesting inability to form hepatic vessels in these hemizygous mice.

**Figure 5.**
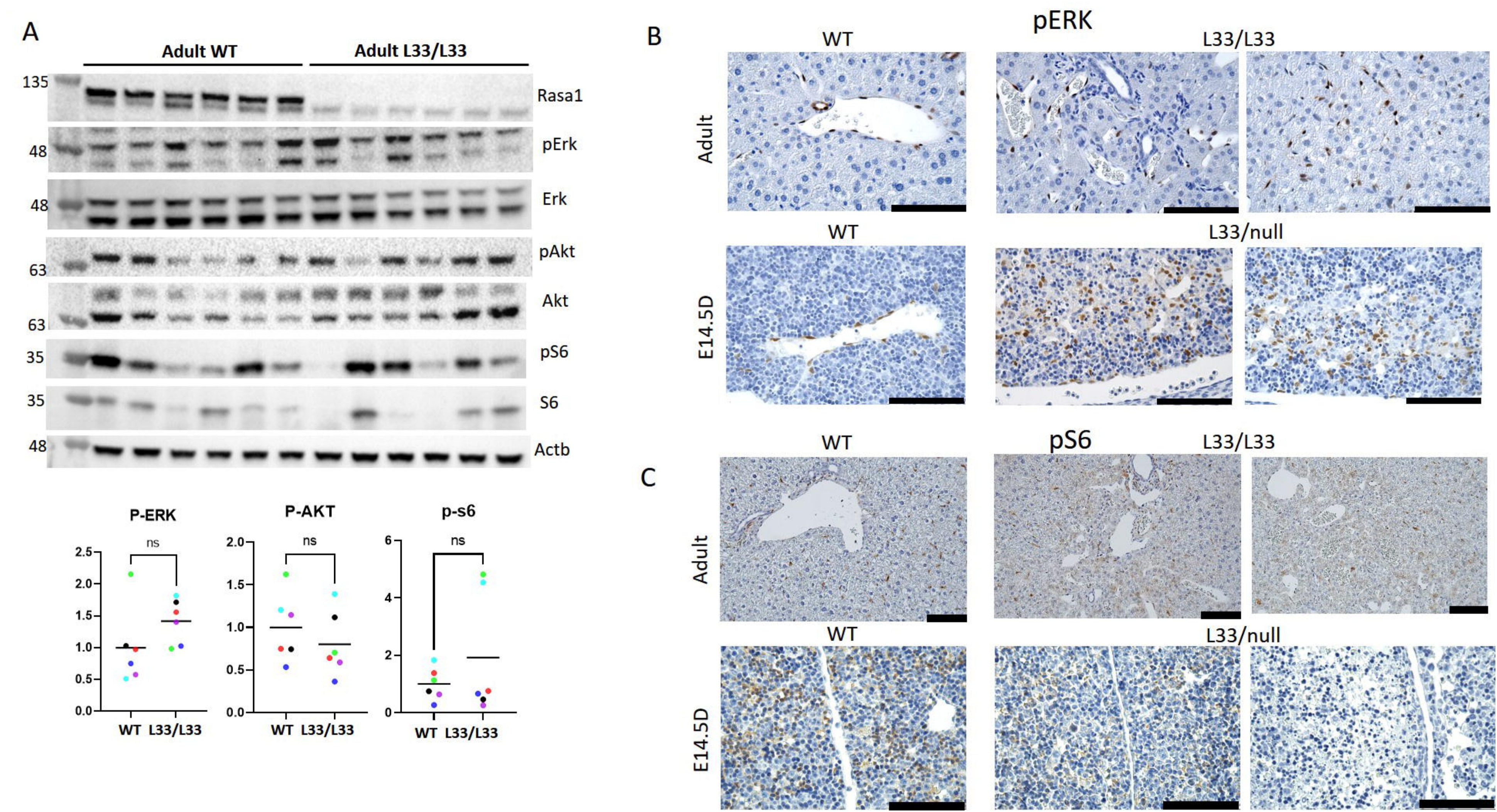
ERK activation in L33 livers. **A)** Western blots showing activation of Rasa1 downstream molecules in 1-year old liver extracts of WT and homozygous L33 mice. Quantification is shown below. **B)** IHC showing Phospho-Erk staining in livers from adult WT and homozygous L33 mice. Observe staining in the nuclei of vessels and bile ducts in WT, and increased staining In L33 livers. Below, phospho-ERK staining in WT and L33/null E14.5D embryo livers. Note the staining of vessels in the WT liver and the staining near damaged regions in L33/null. Scale Bar: 100 µm. **C)** IHC showing no differences of Phospho-S6 staining in livers from adult WT and homozygous L33 mice (above) or e14.5D WT and L33/L38 embryos. Bars: 100 µm.

All these data allow us to conclude that the presence of a single copy of the Rasa1 L33 allele, as is the case in L33/null mice, affects the vascularization of liver, leading to apoptotic death in embryonic state. With two copies of L33, liver vascularization may proceed, although in an aberrant way. Thus, the allele L33 acts as a hypomorphic Rasa1 allele.

## 5. Endothelial-restricted liver effects of the Rasa1 L33 allele

In order to elucidate the effects of the L33 allele in liver, we performed an RNAseq study in adult (1 year-old) WT and L33/L33 mice. Remarkably, these L33 livers displayed very small differences from the WT in the RNA expression patterns, as observed by PCA analysis, which separated samples mainly according to sex and not to genotype (Fig. 6A), with few genes significantly regulated (Fig. 6B). In spite of this similarity, gene ontology analysis clearly identified strong upregulation of terms related to extracellular matrix organization, angiogenesis and lymph vessel and vasculature morphogenesis (Fig. 6C). GSEA analysis confirmed the upregulation of the above-described processes (Fig. 6D), but found no evidence of hepatocyte alteration. The small scale of the transcriptional changes and the clear-cut results obtained in GO and GSEA analysis further suggest that harboring the defective Rasa1 L33 instead of the WT allele does not affect hepatocytes and its effect is limited to other cell types of the liver.

**Figure 6.**
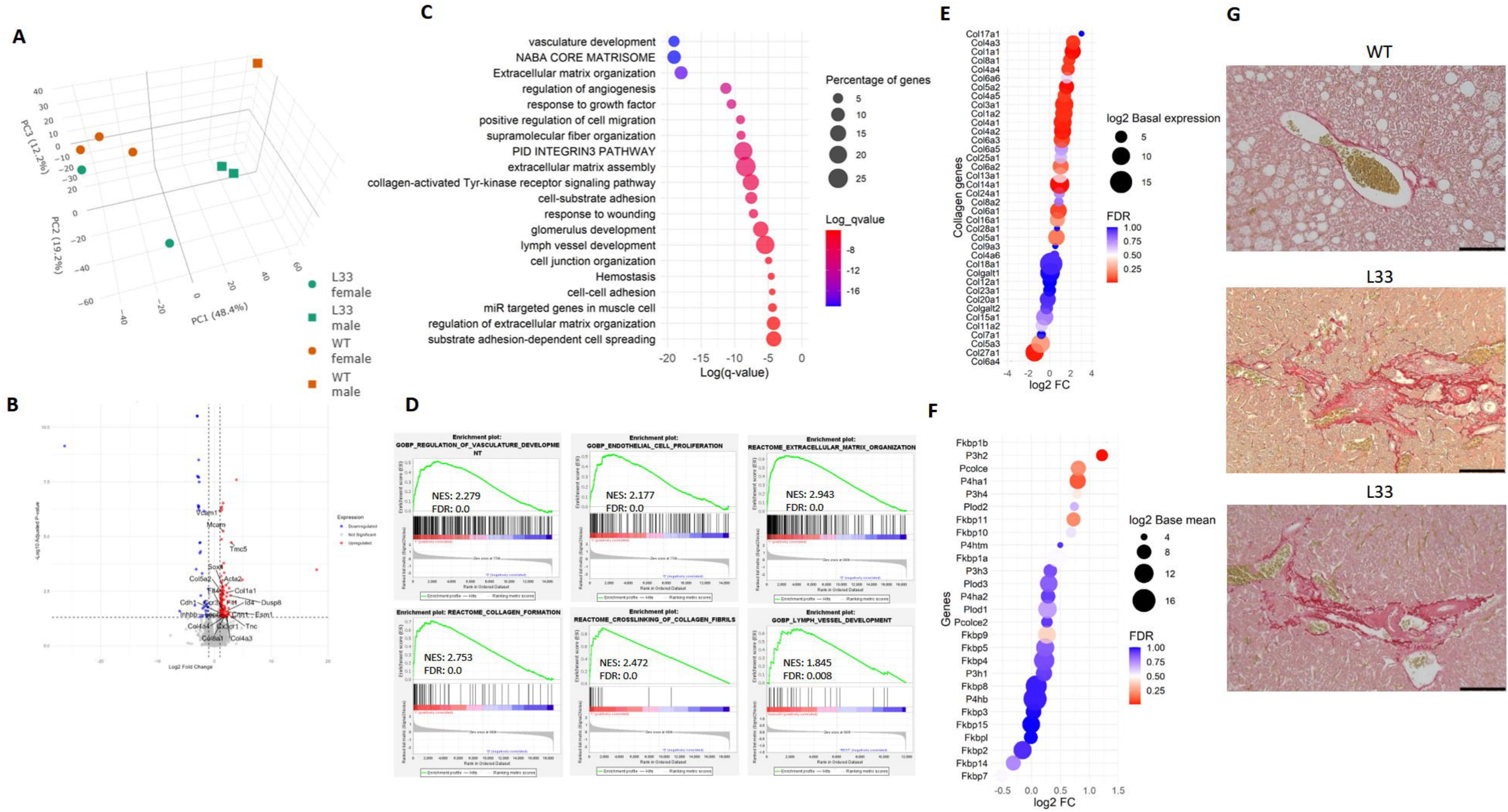
Transcriptome analysis of livers from 1 year old WT and L33 mice. **A)** Principal component analysis of the RNAseq samples from WT and L33 livers. Note that the samples are mainly separated by sex (PC1), while the separation by phenotype lies mostly in PC3. **B)** Volcano plot showing the result of the RNAseq analysis. Some relevant genes are indicated. Vertical dashed lines indicate a fold change of ±2, horizontal dashed line indicates p.adj=0.05. Most of the unlabelled, significant downregulated genes correspond to sex-specific genes. **C)** Plot representing functions upregulated in livers of 1 year-old L33 homozygous mice. Ontologies of upregulated genes were condensated using Metascape. The size of the circles represents the percentage of genes upregulated in each of the collections. **D)** GSEA plots identifying significantly enriched gene signature sets in L33 mice livers. Normalized enrichment score (NES) and false discovery rate (FDR) q-value are provided. **E, F**) Bubble plots representing the regulation of collagens (E) and collagen-processing genes (F) in livers of 1 year-old L33 homozygous mice. The size of each bubble represents the log2-basal expression of each gene, the color indicates the false discovery rate (FDR) and the position along the X-axis the FoldChange. For some of the most representative genes, validation by qPCR is shown in supplementary Figure S4. **G)** Picrosirius staining of collagen is limited to liver vessels and results in increased muscularization of arteries in L33 livers. Bars: 100 µm.

Among the most upregulated genes we found many collagen (Fig. 6E) and collagen-related genes (Fig. 6F). It has been proposed that loss of Rasa1 in endothelial lymphatic cells causes hyperactivation of the pathways downstream of Ras, resulting in overexpression of collagen, defective folding and apoptosis due to endoplasmic reticulum stress (9). We used qPCR to validate the upregulation of collagens and collagen-processing genes in our mice. Overexpression of several collagen genes, mainly Col1a1 and several isoforms of Col4 was confirmed (Supplementary Figure S4A), as well as overexpression of several collagen-processing molecules, mainly P3H2 (Supplementary Figure S4B). In addition, we examined the expression of collagen using picrosirius staining, and confirmed that collagen is expressed mostly in vessels, less intensely in sinusoids and never in hepatocytes (Fig 6G). These results were corroborated by staining with Col1a1 antibody and Masson’s trichromic (not shown) Together, our results agree well with this hypothesis and confirm that mouse liver vessels also overexpress collagens due to the presence of the L33 allele of Rasa1. We did not observe significant apoptotic events (not shown), suggesting that this excess of collagen is not deleterious in adult liver.

We next used bioinformatics to further elucidate which cell types were affected by loss of Rasa1. Hepatocytes constitute the vast majority of liver cells, while non-parenchymal cells—including liver sinusoidal endothelial cells (LSECs), hepatic stellate cells (HSC), cholangiocytes, and immune cells—are present in much smaller but functionally important proportions. While Rasa1 is ubiquitously expressed, our results and those of others (4, 13, 20) suggest that its loss primarily affects endothelial cells. Deconvolution of RNAseq data using CIBERSORTX showed that the endothelial cell population was overrepresented in L33/L33 livers (Fig. 7A and Suppl. Figure S5). To confirm this result, we determined the liver cell type expression of the 30 most-induced genes in L33 livers using LiverCellAtlas. Approximately 50% of these upregulated genes were predominantly expressed in endothelia, 33% in stromal cells and 25% in cholangiocytes. Only one of these 30 genes was significantly (but not predominantly) expressed in hepatocytes (Supplementary Table S1, Supplementary Fig S6). Given that CIBERSORTX does not include a signature specific for lymphatic vessels, we tested other bioinformatic methods. GSEA using gene signatures for all mouse endothelial cell types (21) suggested that arterial, venous and lymphatic endothelia were overrepresented in L33 mice (Fig. 7B and Supl. Figure S7).

**Figure 7.**
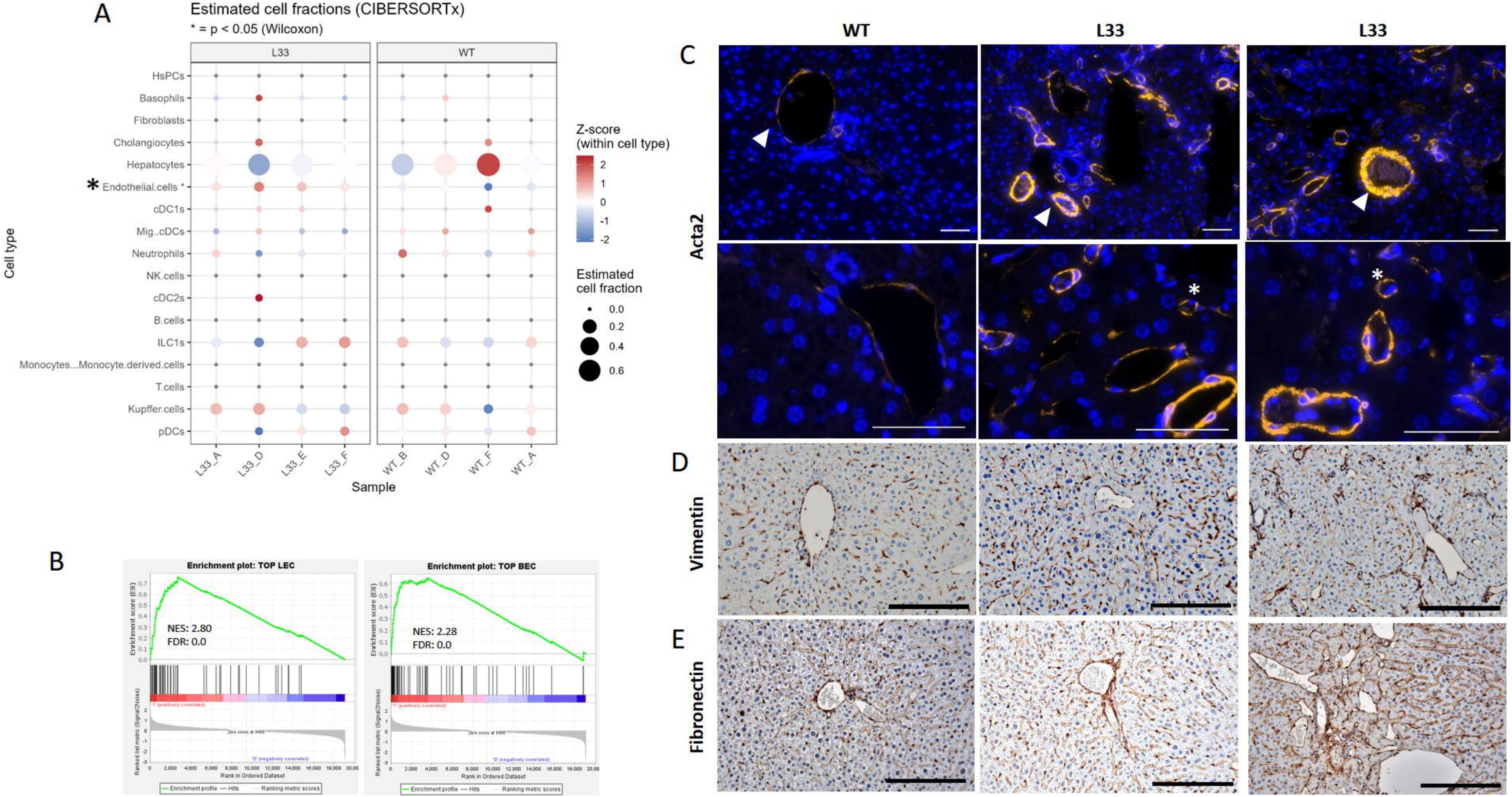
Endothelial cells are the main population affected by Rasa1 L33 allele. **A)** CIBERSORTx-estimated cell type composition in L33 vs. WT liver samples. Dot plot showing CIBERSORTx-estimated cell fractions for 10 cell types across RNAseq samples. Dot size represents the estimated cell fraction; dot color represents the row Z-score (each cell type scaled independently across all samples) to allow visual comparison of relative differences across cell types with different absolute abundance ranges. Asterisk (*) denotes cell types with a statistically significant difference between groups (Wilcoxon test, p = 0.029). **B)** GSEA plots identifying significantly enriched lymphoid (TOP LEC) and blood (TOP BEC) endothelial gene signature sets in L33 mice livers. Normalized enrichment score (NES) and false discovery rate (FDR) q-value are provided. **C)** Immunofluorescence showing smooth muscle actin (Acta2) staining (yellow). Observe the increased staining of large and small vessels at low magnifications (arrowheads), as well as the staining in endothelial sinusoid cells at high magnifications (asterisks). Nuclei are stained blue with DAPI. Bar: 50 µm. **D, E)** IHC using vimentin (**E**) or fibronectin (**F**) antibodes show increased staining in L33 livers but maintaining the pattern (Bar: 100 µm).

All these results strongly indicate that endothelial cells are the cells more susceptible to Rasa1 underexpression. But, interestingly, several of the upregulated genes, such as Acta2, collagens or vimentin, are known markers of HSC activation, which is a key process in liver fibrosis (22). While we never observed fibrosis in L33 mice livers, we considered the possibility of HSC activation by analyzing by immunostaining the expression of several of these markers. Immunofluorescence using a Sma antibody showed that its overexpression is localized mainly in endothelial cells of small and large vessels, and sporadic sinusoidal endothelial cells, while HSC do not seem to express Sma (Fig. 7C). Similarly, increased expression of vimentin in L33 livers seems to be limited to endothelial (vessels and sinusoids) cells, without involvement of HSC, and the increase in expression is attributed to the pronounced development of these structures in L33 mice (Fig. 7D). Another upregulated gene, fibronectin, is required for collagen assembly, and can be produced by several liver cells, in particular by activated HSC or LSECs. IHC of fibronectin also demonstrated an increased pattern of expression in L33 mice, but similar to WT, mainly in vessels and LSECs (Fig. 7E and S4C). In addition, we never observed activated HSC, which have a characteristic morphology (not shown). All of these results agree well with our previous analysis and reinforce the conclusion that endothelial liver cells (lymphatics, blood and sinusoidal) are the only population affected by the presence of the L33 allele.

### 6. L33-Rasa1 causes heart alterations

Rasa1 null embryos die at E10.5D-E11.5D, showing cardiovascular anomalies, principally a distended pericardial sac. (11, 13). We decided to study the alterations of hearts in our mice. L33/null E14.5D embryos suffered an evident enlargement of the pericardial sac that manifested as elongation and roundness of the apex, and reduction of the size of the heart (Fig 8A). These findings are likely explained by increased pressure of the fluid, leading to pericardial effusion (hydropericardium). Interestingly, pericardial effusion and skin edema are signs defining non-immune hydrops fetalis (23).

**Figure 8.**
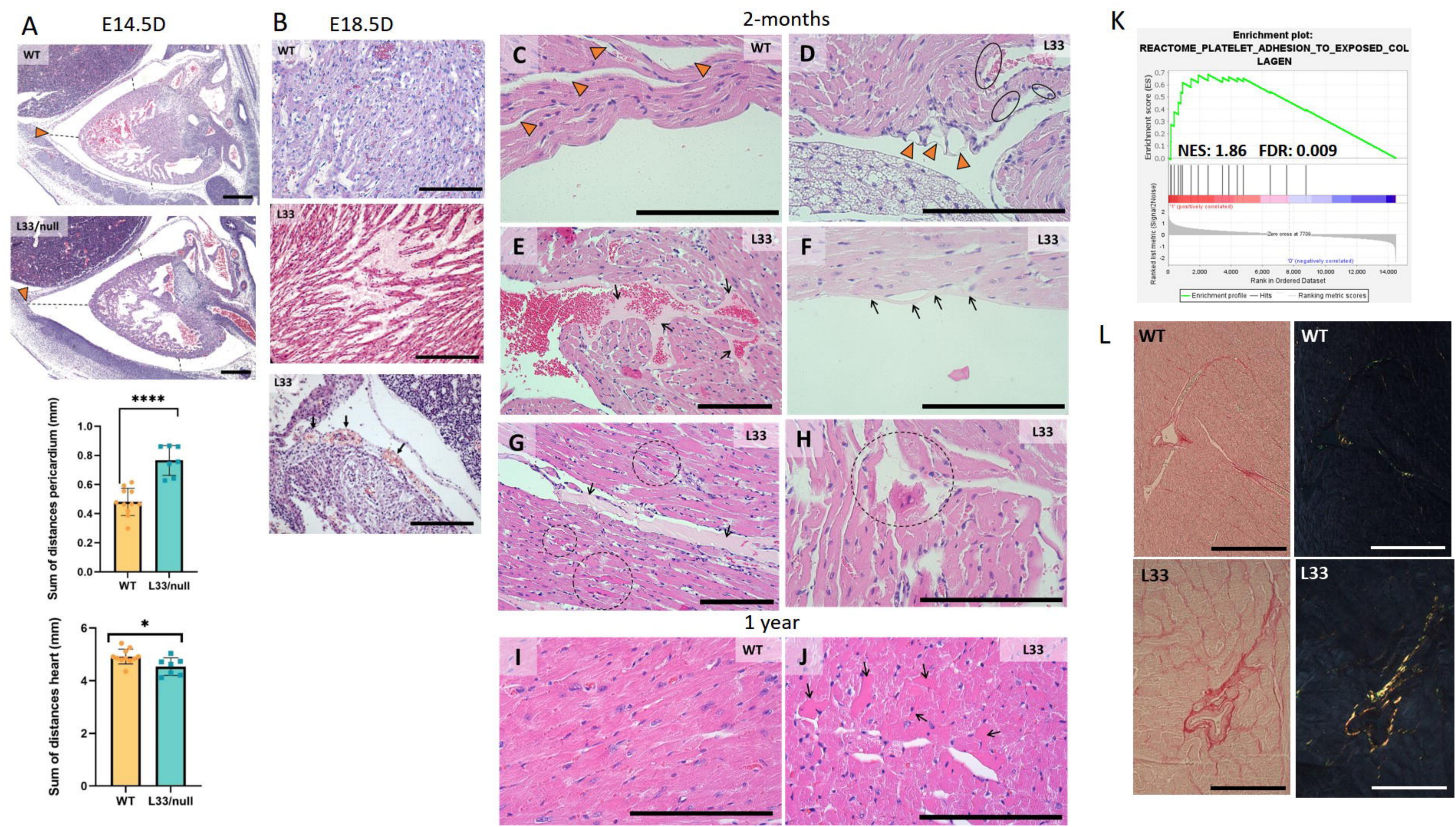
Cardiac alterations in L33 mice. **A**) Alterations in embryonic E14.5D hearts of the L33/null line. Representative hematoxylin–eosin–stained sections of hearts from WT (above) and L33/null (below) genotypes are shown. L33/null embryos exhibited markedly enlarged pericardial cavities with rounded apices (hydropericardium; arrowhead). Graphs underneath represent the sum of the distances between the pericardial sac and the heart (dashed lines), and the combined measurements of heart length and width. Pericardial sacs in L33/null embryos were significantly larger and their hearts were significantly smaller than those in wild-type embryos. (\**) p < 0.05;* (****) p < 0.0001, unpaired t-Test). Bar, 100 µm. **B)** Alterations in embryonic E18.5D hearts of the L33/L33 line. (Top) Wild-type heart showing normal muscle fibers, (Middle) Heart from an L33/L33 embryo with a mild phenotype, displaying thin, intensely eosinophilic muscle fibers with condensed nuclei. (Bottom) Heart from an L33/L33 embryo with a severe phenotype, highlighting areas of dilation and vascular congestion in the epicardium (arrows). Bar, 100 µm. (**C-H)** Morphological characterization of hearts from 2-month-old L33 mice. (C) Heart from a wild-type animal, showing lymphatic and blood vessels (orange arrowheads). (D) Heart from a L33/L33 animal, displaying dilations in the lymphatic vessels (indicated by arrowheads) and discontinuity of the endothelia (ellipses). (E) Platelet plug in the heart of an L33/L33 animal (arrows). (F) Thin platelet plug in an L33/L33 mouse, covering damaged endocardium (arrows). (G) Platelet plug in the heart of an L33/L33 animal (arrow), surrounded by areas of ischemic necrosis of cardiomyocyte (circles). **(H)** Necrotic area (circle) in cardiomyocytes in another L33 animal. Bar, 100 µm. **(I, J)** Necrosis in 1 year old L33/L33 hearts: Observe the accumulation of necrotic fibers (arrows) in the heart of L33/L33 mice (J), as compared to WT (I). Bar: 100 µm. **K)** GSEA analysis of liver RNAseq data showing uprregulation of genes related to platelet adhesion to exposed collagen in L33/L33 mice. **L)** Picrosirius staining of adult WT and L33/L33 mice. Pictures on the right under polarized light confirm the increase in collagen production. Bar: 100 µm.

On the contrary, the hearts of the homozygous L33 embryos (E18.5D) did not display enlargement of the pericardial sacs (not shown). However, we detected the occasional presence of congestion and thin, eosinophilic myocardial fibres with condensed nuclei, which could be indicative of hyaline necrosis (Fig. 8B). Given that these findings were found so early in development, we went back to check the adult homozygous L33 animals to find out if these problems were also present and could explain the reduction in half-life of these animals. Careful analysis of the histology of the hearts uncovered several defects, such as lymph and blood vessel dilatation with defective lymphatic vascular endothelia (Fig. 8D) and necrotic areas in the cardiac fibres, often in the vicinity of platelet plugs (Figs. 8E-G). Although these defects were already present in many young animals (as early as 2 months), they did not worsen in older mice (12 months, Fig. 8I-J) and were observed less frequently, suggesting that animals with more severe phenotype die early.

Interestingly, GSEA analysis of liver RNAseq uncovered the induction of the “Platelet adhesion to exposed collagen” reactome pathway (Fig 8K), suggesting a possible cause for the observed alterations. Since overproduction of aberrant collagen seems to be the main consequence of Rasa1 loss, we analyzed the hearts of 1-year old animals to look for overproduction of collagen. Picrosirius staining revealed an evident increase of collagen deposition around blood vessels (Fig. 8L).

All considered, we conclude that while a single copy of the defective L33 allele is responsible for pericardial effusion, two copies allow a normal heart development, except for occasional hyaline necrosis and platelet plugs that may be the reason for the greater mortality of these animals.

## Discussion

In this paper, we report a hypomorphic Rasa1 allele generated by CRISPR/Cas9 that permits postnatal survival of mice yet produces a reproducible vasculopathy in liver and heart. This murine model develops blood vessel malformations reminiscent of CM-AVM in an internal organ, arising in the context of constitutive, germline reduction of Rasa1 dosage. While conditional knockout models based on tamoxifen-inducible Cre recombinases exist (20) and could in principle be studied for similar phenotypes, their post-natal characterization for vascular malformations in internal organs remains largely unreported.

### What is the L33 allele?

It is well established that lack of Rasa1 is lethal during embryonic development. Several groups (including ours) have constructed mice lacking expression of Rasa1 (10–12, 17); all these animals die in utero around day E9.5D. In all previous studies, removal of an exon caused a frameshift that triggered nonsense-mediated RNA decay. In contrast, the ATG deletion in L33 animals does not alter the reading frame and consequently the RNA is present at levels comparable to WT (Fig 1C and RNAseq data), allowing translation from alternative start sites. Three well characterized antibodies fail to recognize the canonical Rasa1 protein in L33 homozygous animals, although a minor, faint band of slightly reduced size is consistently detected (supplementary Fig. 1), suggesting that a different form of Rasa1 is expressed. Immunoprecipitation with p190RhoGAP confirms the presence of a small amount of a functional Rasa1 isoform that retains at least the SH2-mediated interaction capacity.

The most parsimonious explanation for the minor band is translation initiation from a non-AUG codon downstream of the deleted region. Non-AUG translation initiation is pervasive in mammals, with CUG (Leu) being the most frequent alternative start codon (24). Well-characterized examples include c-MYC, FGF2, and VEGFA, all of which use upstream or downstream CUG codons in addition to their canonical AUG (24). In the *Rasa1* coding sequence, several leucine codons (Leu41, Leu51, Leu71) downstream of the deleted ATG could serve this function, and translation from any of them would produce a protein of approximately the observed molecular weight (∼115 kDa, Suppl. Fig. 1C). TISpredictor analysis of Kozak context at these CUG sites (25) supports this possibility, predicting initiation efficiency comparable to or exceeding that of the bona fide AUG at some positions (Suppl. Fig. 1C). The alternative possibility—translation from Met226, corresponding to the annotated isoform Q91VX7 in Uniprot—was ruled out both by the size discrepancy on calibrated western blots and by in vitro overexpression experiments (Suppl. Fig. 1). RNAseq splicing analysis further ruled out alternative first exons. Definitive identification of the initiation codon by the Edman degradation method was unsuccessful, presumably because the N-terminal amino acid is acetylated, as has been described for human RASA1 (26). Taken together, the most plausible interpretation is that the L33 allele produces a near-full-length Rasa1 protein initiated at a CUG codon, at approximately 10% of wild-type levels, and that this reduced amount is sufficient—though barely—to support survival.

### A dosage-sensitive survival threshold for Rasa1

A previous study suggested that the phenotype of mice in which Rasa1 has been knocked down by shRNA correlates with the levels of Rasa1 expression (17). By establishing a panel of mice with graded Rasa1 dosage —WT/WT, WT/L33, WT/null, L33/L33, and L33/null- we can now confirm and extend this hypothesis: animals with a single copy of wild type Rasa1 (WT/L33 and WT/null) were indistinguishable from WT animals at all levels examined, consistent with previous reports (11). Animals homozygous for L33 survived postnatally but with reduced birth rates and shortened lifespan, while reduction of Rasa1 to a single copy of the L33 allele (L33/null animals) was invariably lethal, with E14.5D embryos displaying severe histological alterations. Importantly, consistent results were obtained with two independent mouse lines (L31 and L33), excluding integration artifacts as a confounding factor.

The cause of death in L33/null embryos appears to be primarily vascular. These embryos show pronounced skin edema, tortuous and dilated lymphatic and blood vessels, reduced vascularization, and occasional haemorrhagic foci. Histological examination, however, identifies the liver as the most severely affected organ, with dilated and avascular sinusoids, hepatocyte necrosis, and apoptotic foci detected by active caspase-3 staining. Since hepatic lymphatic vasculature only develops postnatally in mice (27), the apoptosis at E14.5D must primarily affect the forming blood vasculature of the liver, underscoring the particular sensitivity of this organ to reduced Rasa1 dosage (in these embryos we only detected caspase 3 activation in the liver). The constellation of massive edema, pericardial effusion, and hydrops observed in these embryos is strongly reminiscent of non-immune hydrops fetalis (23), a condition that affects approximately 1 in 1000 human pregnancies. Notably, *RASA1* mutations are a recognized cause of hydrops fetalis in humans (28), and *Rasa1* is associated with multiple rasopathies that present with this phenotype (29, 30). The L33/null mice may therefore represent a useful gestational model for this condition— notably the only *Rasa1*-deficient mouse line that can be bred and used to generate affected embryos beyond E10.5.

In homozygous L33/L33 animals, reduced natality likely reflects variable penetrance of the embryonic phenotype: histological analysis of E18.5 embryos revealed subcutaneous edema in all homozygous animals examined, but of variable severity, with the most extreme case showing anasarca and cardiac failure. We hypothesize that the most severely affected embryos die in utero, accounting for the approximately 50% reduction in birth rate of homozygous pups.

### The hepatic phenotype: a novel vascular malformation model

The most striking and consistent finding in adult L33/L33 animals is a progressive hepatic vasculopathy. All one-year-old homozygous animals examined showed macroscopic and histological alterations, including disorganized portal units with increased numbers of blood and lymphatic vessels and bile ducts, tortuous and dilated vascular courses sectioned at multiple planes, and accumulation of collagen around vessels. These structures are reminiscent of the vascular malformations observed in the skin of CM-AVM1 patients (14), where loss of heterozygosity at *RASA1* leads to focal vascular anomalies. The current model of CM-AVM1 posits that somatic second-hit mutations in *RASA1* are required for malformation development (31, 32); while most documented lesions are cutaneous due to their visibility, life-threatening malformations in visceral organs, including the brain and lungs, are well recognized (2, 33). Hepatic vascular malformations have been reported in at least one CM-AVM patient (16), suggesting that the liver may be affected more frequently than currently appreciated, possibly because hepatic lesions in the context of systemic CM-AVM are underdiagnosed.

Why is the liver specifically vulnerable in L33 mice? One possibility is that murine hepatic endothelial cells are particularly sensitive to very low levels of Rasa1, and that in this organ the baseline Rasa1 dosage provided by the L33 allele is insufficient to fully suppress endothelial Ras-ERK activation. Consistent with this, ERK phosphorylation is detected in endothelial cells of L33 livers but not in hepatocytes (Fig. 5B), and the penetrance of ERK activation is variable, mirroring the variability of the morphological phenotype. In humans, the equivalent of a second hit in hepatic endothelium may occur more rarely or produce less severe structural disruption than in other organs, which could explain why liver involvement is not a prominent feature of CM-AVM1 syndrome. Further studies in patient cohorts, including systematic evaluation of liver vasculature, will be necessary to resolve this question.

The only consistent biochemical abnormality detected in L33/L33 animals is elevated circulating bile acids. Since hepatocyte function is intact by all other biochemical parameters, and bile canaliculi are circumscribed by hepatocyte membranes sealed by tight junctions rather than by endothelial cells, we interpret the elevated bile acids as a consequence of structural disorganization of the portal units—either leakage across disrupted biliary anatomy or impaired recirculation through abnormal lymphatic vessels—rather than intrinsic hepatocyte dysfunction.

### Endothelial specificity of the L33 phenotype

Multiple converging lines of evidence establish that the primary cellular target of the L33 allele is the endothelium. Phosphorylated ERK is detected exclusively in endothelial cells of adult liver (Fig. 5B). Transcriptomic deconvolution using CIBERSORTX and GSEA with cell-type-specific gene signatures (21) consistently identify increases in lymphatic, venous, and sinusoidal endothelial populations in L33 livers (Suppl. Figs. S5, S7). Approximately 50% of the 30 most upregulated genes in L33 livers are predominantly expressed in endothelial cells in published single-cell atlases (LiverCellAtlas; Suppl. Table S1, Suppl. Fig. S6), with an additional 33% in stromal cells and 25% in cholangiocytes; only one gene showed significant expression in hepatocytes. Gene ontology and GSEA analyses identify upregulation of terms related to extracellular matrix organization, angiogenesis, and lymph vessel morphogenesis, with no evidence of hepatocyte pathway perturbation (Fig. 6C-D).

Among the most consistently upregulated genes are multiple collagen isoforms and collagen-processing enzymes, particularly Col1a1, Col4 isoforms, and P3H2. This is consistent with the hypothesis that loss of Rasa1 in endothelial lymphatic cells causes hyperactivation of Ras downstream pathways, leading to collagen overexpression, defective folding, and endoplasmic reticulum stress (9). Collagen deposition in L33 livers is confined to vessels and sinusoids, and is absent from hepatocytes (Fig. 7A). Importantly, although several upregulated genes—including Acta2, collagens, and vimentin—are classical markers of hepatic stellate cell (HSC) activation and fibrosis (22), histological and immunohistochemical analysis reveal that their overexpression is restricted to endothelial cells of blood and lymphatic vessels and sinusoids. We found no morphological evidence of HSC activation, no fibrosis, and no alteration in Oil Red distribution. The apparent fibrotic signature in the transcriptome therefore reflects endothelial expansion and collagen remodeling rather than true fibrogenesis, and underscores the importance of cell-type resolution when interpreting bulk RNAseq in organs with complex cellular composition.

### Cardiac findings

Cardiac involvement in L33 mice adds further complexity to the phenotype. In L33/null E14.5 embryos, pericardial effusion causes evident cardiac enlargement as a consequence of hydropericardium and heart compressive atrophy, consistent with the cardiovascular anomalies described in *Rasa1* null embryos (11, 13) and with non-immune hydrops fetalis. In contrast, homozygous L33/L33 animals develop a distinct, post-natal cardiac phenotype characterized by lymphatic and blood vessel dilatation, vascular congestion, focal myocardial necrosis, and platelet plugs in the vicinity of necrotic areas. The observation that GSEA analysis of liver transcriptomics reveals upregulation of the “Platelet adhesion to exposed collagen” reactome pathway (Fig. 8K) suggests a mechanistic link: aberrant collagen deposition in vascular walls may expose substrates for platelet adhesion (34), initiating microvascular occlusion and downstream ischemic necrosis. The temporal pattern supports this interpretation: cardiac defects are detectable as early as two months of age but do not worsen in older animals, suggesting that mice with a more severe cardiac phenotype die early, with survivors representing a selected subpopulation with milder vascular pathology.

It is worth noting that thromboembolic and cardiac complications of this nature are not prominently described in CM-AVM1 patients. This may reflect true biological differences between human and murine cardiovascular systems, differences in the hemodynamic consequences of portal vascular malformations, or ascertainment bias in clinical series. Fast-flow vascular malformations in humans are not typically associated with thrombosis, which further distinguishes the murine cardiac phenotype from the human disease context.

### Comparison with existing murine models and relevance to human disease

The L33 allele differs fundamentally from previously described *Rasa1*-deficient mouse models. Germline null alleles are embryonic lethal at E9.5-E10.5 (11, 12). Tamoxifen-inducible endothelial Cre models allow postnatal deletion of *Rasa1* and produce lymphatic valve defects and lymphatic hyperplasia (Lapinski et al. 2012; 2017), but these are acquired defects in an already-formed vascular system and, to our knowledge, the liver and cardiac vasculature of these animals have not been systematically characterized. The L33 model thus occupies a unique niche: constitutive hypomorphic *Rasa1* expression throughout development, at levels low enough to cause endothelial dysfunction but high enough to permit survival to adulthood.

From a translational perspective, L33 mice share several features with CM-AVM1 patients: focal vascular malformations, endothelial ERK hyperactivation, collagen overproduction in affected vessels, lymphatic dysfunction. At the same time, L33 mice do not spontaneously develop cutaneous vascular malformations, the hallmark of CM-AVM1 in humans. This likely reflects the requirement in humans for a post-natal somatic second hit in a specific tissue, which is not necessary in L33 mice given that this allele is present in all cells. Conversely, the murine liver appears to be inherently more sensitive to reduced Rasa1 dosage, possibly due to the high metabolic demands and unique vascular architecture of this organ, leading to a constitutive hepatic phenotype that may have no direct equivalent in most human patients.

Prior work has shown that MEK1/2 inhibition partially reverses vascular phenotypes in *Rasa1* mutant mice and zebrafish (9, 35), and treatment with trametinib, a MEK inhibitor, has produced clinical improvements in patients with arteriovenous malformations including CM-AVM (reviewed in (36)). However, systemic MEK inhibition carries a broad adverse-effect profile. An emerging strategy is to deliver MEK inhibitors via nanoparticles, which preferentially accumulate in geometrically complex or leaky vascular beds (37), thereby concentrating the drug in the malformed vasculature while limiting systemic exposure. The L33 model, with its reproducible hepatic vasculopathy and its compatibility with long-term studies, is well suited for preclinical evaluation of such targeted delivery approaches.

### Conclusions

In summary, the L33 *Rasa1* allele defines a dosage threshold below which endothelial-specific vascular dysregulation leads to progressive organ damage, and above which survival is possible at the cost of persistent but variable vasculopathy. L33 mice constitute a tractable, clinically relevant hypomorphic model that recapitulates partial RASA1 deficiency with incomplete penetrance and organ selectivity. The model is suited for mechanistic dissection of the endothelial-specific consequences of reduced RASA1 activity, for identification of genetic or environmental modifiers of penetrance, and for preclinical testing of interventions aimed at normalizing endothelial Ras-ERK signaling, limiting pathological collagen deposition, or preventing platelet-collagen-mediated microvascular injury. Because the allele permits survival to adulthood and breeding, it also enables longitudinal studies of disease progression and therapeutic windows that are inaccessible in null models. Future work should address whether similar hepatic sensitivity to RASA1 dosage exists in human patients, and whether targeted endothelial delivery of Ras pathway inhibitors can reverse established vascular malformations in this system.

## Methods

### Generation of mice with Rasa1 edited alleles

For the generation of edited mice by *in vitro* electroporation, 10-12 week-old B6D2F1 female mice were used. In vitro electroporation with the ribonucleoprotein complex was performed in 0.5 day-old embryos using a NEPA21 electroporator system as previously described (12). Guide RNAs from Integrated DNA Technologies (IDT, Coralville, IA) consisted of a duplex system: Alt-R CRISPR-Cas9 crRNA + Alt-R CRISPR-Cas9 tracrRNA. The crRNA sequences are listed in supplementary Table SIII. Assembly of the ribonucleoprotein complex, electroporation of zygote, embryo culture, oviduct transfer and characterization of genome alterations in born animals was performed as described (12). Primers for genotype analyses are listed in supplementary Table SIII. All animal experimental procedures were performed according to European and Spanish laws and regulations (2007/526/CE) and approved by the Ethics Committee for Animal Welfare of CIEMAT (OEBA) and by the legal authority “Consejería de Medio Ambiente y Ordenación del Territorio y Sostenibilidad” (protocol codes PROEX 229/17, 066-19 and 247.7-24). Mice were housed at the CIEMAT laboratory Animal Facility (registration number ES280790000183) with free access to standard chow and water.

Wild-type littermates derived from the same breeding pairs were used as controls throughout the study. Transgenic and control mice were housed under the same conditions and consistently analyzed in parallel under the same experimental conditions. The number of animals used for each type of experiment was determined according to the scientific objectives and experimental design approved by our institutional animal welfare committee. Sample-size calculations were performed using MedCalc, taking into account our extensive experience in characterizing transgenic mouse models and the principles of the 3Rs (Replacement, Reduction, and Refinement). The proposed animal numbers were reviewed and approved by the relevant scientific and ethical committees to ensure robust phenotypic characterization while minimizing unnecessary animal use. The number of animals used (n) is provided in each figure legend.

### RNAseq and bioinformatic analysis

RNA was prepared from whole livers of 1 year-old mice. RNAs were extracted using Qiazol, followed by DNAse I treatment and column cleaning. Samples were subjected to quality control, and only those with a RIN>9 were used. RNAseq was performed by Macrogen (Seoul, Korea), using Illumina NovaSeq in 2X150 bp configuration. Samples were subjected to polyA-selection and at least 20 million reads per sample were obtained. Sequence reads were trimmed using Trimmomatic v.0.36, and mapped to the GRCm38 reference genome available on ENSEMBL using the STAR aligner v.2.5.2b. Unique gene hit counts were calculated by using featureCounts from the Subread package v.1.5.2. The hit counts were summarized and reported using the gene_id feature in the annotation file. Only unique reads that fell within exon regions were counted. Differential expression was performed using DESeq2. Normalization, PCA and other analysis were performed using Rstudio. Genes not presenting at least 10 counts in 3 different samples were filtered out.

Exploratory Gene Ontology was performed with ToppFun (38) (https://toppgene.cchmc.org), using a FDR (B&H) <0.05. Enriched GO terms were concentrated using Metascape (39). Only ontology terms containing at least three regulated genes were used. Graphs were drawn using ggplot2 in Rstudio.

For GSEA, RNAseq raw counts were normalized using TMM. Genes with less than 5 counts in 3 different samples were filtered out. GSEA 4.2.3 (40) was run using geneset permutations, weighted enrichment statistics and Signal2Noise as metric for ranking. Murine and human MSigDB genesets (41) were used (MSigDB v2023.1.Hs and MSigDB v2023.1.Mm, both updated on March 2025). For the analysis of endothelial cell types, common and specific endothelial subtype genesets were extracted from supplementary Tables S2 and S4 of (21).

### Cell type deconvolution

For Cibersortx (42), a custom signature matrix was constructed using scRNAseq data from the Liver Cell Atlas (https://www.livercellatlas.org). To this aim, we downloaded the files corresponding to Mouse livers (Liver Cell Atlas: Mouse StSt), samples “All liver cells” (43). The signature matrix was constructed in R using Seurat. Around 15000 genes (75%) were present both in the signature and the RNAseq bulk data, which is an adequate value. Next, the signature matrix and bulk data (normalized by TMM) were uploaded to Cibersortx (https://cibersortx.stanford.edu). For imputations, module 2 (“Impute Cell Fractions”) was selected, disabling quantile normalization (as recommended for RNAseq data) and setting permutations to 100. The data were analyzed and represented using GraphPad.

For cell type expression analysis using Liver Cell Atlas (43), upregulated genes were filtered (adj. p. val<0.05) and ranked by descending log2FC value. Expression of these genes was individually assesed using LiverCellAtlas mouse data (https://www.livercellatlas.org/umap-ststmouseAll.php) (option: ordering dots). Only genes that are expressed in at least 0.5% of the cells are shown.

### Quantitative PCR

The reverse transcription reaction was performed using the High-Capacity cDNA Reverse Transcription Kit (Applied Biosystems) for mRNA. Quantitative RT-PCR (qRT-PCR) was performed using a QuantStudio™ 5 Real-Time PCR System and GoTaq qPCR Master Mix (Promega) for mRNA. The sequences of the oligonucleotides used are listed in Supplementary Table III. For normalization, the geometrical mean of *Tbp* and *Actb* expression values was used. Fold changes were calculated using the ΔΔCt formula 2.

### Western bot analysis

Protein extracts were obtained from the livers of embryo or adult mice. Total protein extracts (40 μg) were separated by SDS-PAGE in 4-15% gels, transferred to membranes, and probed with primary antibodies (listed in Supplementary Table SII). Proteins were visualized with the Supersignal West Pico Chemiluminescent Substrate (Pierce Biotechnology, Inc., Illinois, USA). Densitometric analysis was performed with ImageLab software versión 6.1.0. For normalization, Ponceau or ACTB stainings were performed.

### Immunoprecipitation

For immunoprecipitation, 200 µg of total protein extract was incubated with 1 µL of mouse IgG antibody and 20 µL of Protein A/G PLUS-Agarose beads (Santa Cruz Biotechnology) at 4°C with agitation for 30 min. After centrifugation, the supernatant was incubated with 1 µg of the primary anti-RASA1 antibody for 2 h at 4°C with agitation. Subsequently, 20 µL of Protein A/G PLUS-Agarose beads were added, and the samples were incubated overnight at 4°C with agitation. The supernatant was discarded, and the pellet was washed three times with washing buffer containing 1 mM EDTA and 1 mM PMSF in 1× PBS. Finally, the pellet was resuspended in 1× Laemmli sample buffer (Bio-Rad) supplemented with β-mercaptoethanol and heated at 95°C for 5 min. The samples were then processed following the same procedure described for Western blot analysis.

### Histology and immunohistochemistry

Murine organs or embryos were fixed in 10% buffered formalin and embedded in paraffin. Sections were stained with H&E and histopathological evaluation was performed by an experimented pathologist (AB). Information on the antibodies used is provided in Supplementary Table SII.

### Picrosirius staining

Sections were deparaffinized, rehydrated and submerged in picro-sirius red solution (Sigma) for 60 minutes. Then, they were washed twice for 5 min with 5% acetic acid followed by absolute alcohol. Slides were dehydrated, cleared and mounted, and were photographed using standard and polarized light microscopy.

### Lymphatic vessel functional assay

The assays were performed in the ears of 6-month-old adult male mice. Following anesthesia, 3 µL of 1.5% Evans blue dye was injected subcutaneously into the ears using 30-gauge needles. The ears were photographed 2 min after dye injection. The images were analyzed using ImageJ software, and the percentage of the ear area covered by the dye was quantified. The results were compared using Student’s t-test, with the confidence interval set at 95%.

### Biochemical and hematological analyses

Peripheral blood (collected from the tail or femoral vein) or intracardiac blood was collected into heparin-containing tubes (Sarstedt) from animals in two age groups: young mice (2–4 months old) and aged mice (>1 year old). Biochemical analyses were performed using the SMT-120V analyzer (Seamaty) with Comprehensive Plus rotors (Seamaty), which allow the analysis of 23 parameters.

### Statistical analysis

GraphPad Prism (v10.6.1) was used for the statistical analysis of all non-transcriptomic experiments. Since sample sizes were below 30 in all cases, data normality was assessed using the Shapiro–Wilk test. For normally distributed data, group means were compared using the Student’s t test. When the assumption of equal variances was not met, Welch’s correction was applied to account for unequal standard deviations. For non-normally distributed data, the nonparametric Mann–Whitney U test was used to assess differences between groups. In this study, statistical significance is indicated as follows: *p<0.05; **p<0.01; ***p<0.005; ****p<0.001; and not significant (ns), p>0.05.

## Data availability

RNA-seq data are being uploaded to the Gene Expression Omnibus (GEO) database.

## Acknowledgments

The authors would like to thank Jesús Martínez, Edilia de Almeida for the careful maintenance of animals; Pilar Hernández and Federico Sánchez-Sierra for the histological processing and staining; Miguel Quintanilla (IIB, Madrid) fro providing the podoplanin antibody, Julio García-Murias, Joaquín Martínez-Ambrós and Adrián Tejero for excellent technical help, Soledad Moreno, Aurora de la Cal, María del Carmen Sánchez, María Jesús Arias and Sergio Losada for dedicated administrative help.

## Author contributions

RSB and RMG (with help from PN, AP, AR and MN) performed most of the experiments, genotyped the mice, collected samples and took care of the mice. AB, AR, MLC and MN performed the histopathological analysis. MN and RMG performed the bioinformatic analysis. MN and AR initiated, conceptualized and designed the study. MN wrote the first draft of the paper. All authors discussed the results and commented on or edited the paper.

