## Supplemental Figures and Tables for "A mouse model reveals new roles of Rasa1 in the liver"

### Supplementary Figures

A

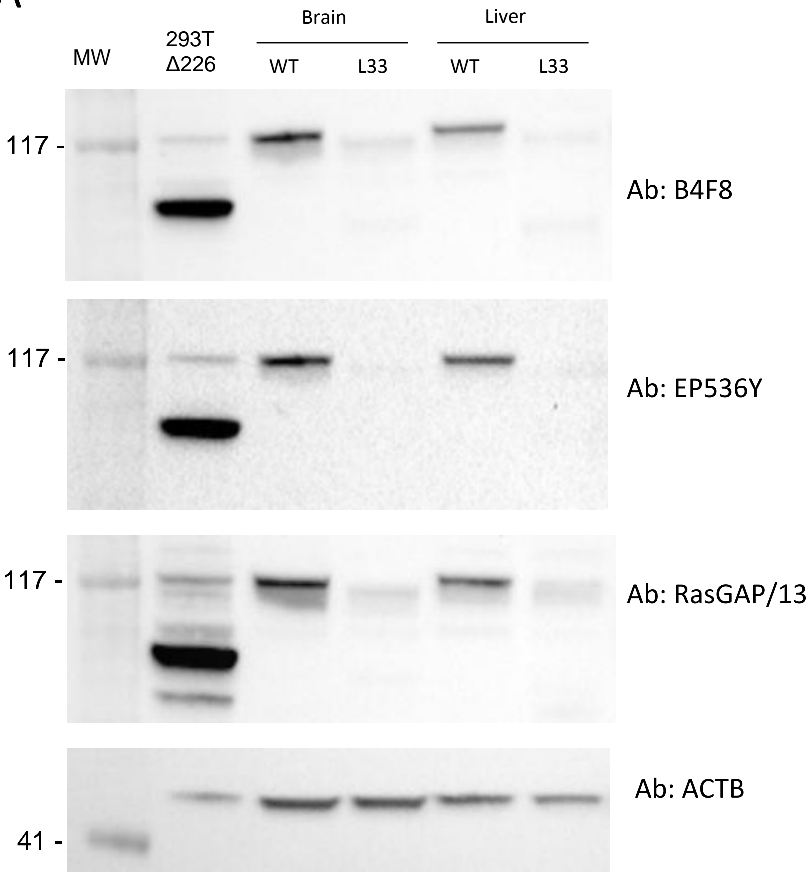



B

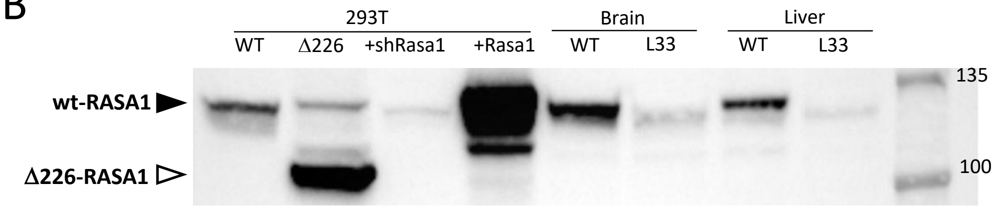



C

| Start | Length | MW | pI | Sequence | Score |
| --- | --- | --- | --- | --- | --- |
| Met1 | 1038 | 115429 | 6.15 | TTCAAC**ATG**A | 0.82 |
| Leu41 | 998 | 111865 | 6.20 | GCG<u>G</u>CCC**TG**C | 0.78 |
| Leu51 | 988 | 110988 | 6.20 | CCC<u>G</u>GGC**TG**<u>G</u> | 0.8 |
| Leu56 | 983 | 110502 | 6.32 | GCC<u>G</u>ACT**TG**<u>G</u> | 0.85 |
| Leu71 | 968 | 109268 | 6.32 | GGGTTCC**TG**<u>G</u> | 0.66 |
| | | | | GCC<u>R</u>CC**ATG**<u>G</u> | consensus |

**Supplementary Figure S1. A**), Western blots showing hibridation of liver and brain extracts from WT and homozygous L33 mice using three different antibodies for Rasa1: B4F8, EP536Y and RasGAP/13. Protein from HEK293T cells overexpressing a Rasa1 Δ226 construct is loaded in the first lane. Below, ACTB loading control. **B)** Western Blot showing the specificity of the Rasa1 B4F8 antibody. 293T cells WT or expressing either the Δ226 construct, an shRNA1 to interfere with Rasa1 expression or the full length Rasa1 gene were tested alongside with liver and brain extracts of WT and L33 mice. **C)** Possible transcription start sites and calculated MW and calculated isoelectric points (pI) for the edited Rasa1 gene. The Kozak consensus sequence is shown below. The two more important residues are underlined, note that they are not present in the wild-type Met1 sequence. The score according to TISPredictor (25) Is shown.

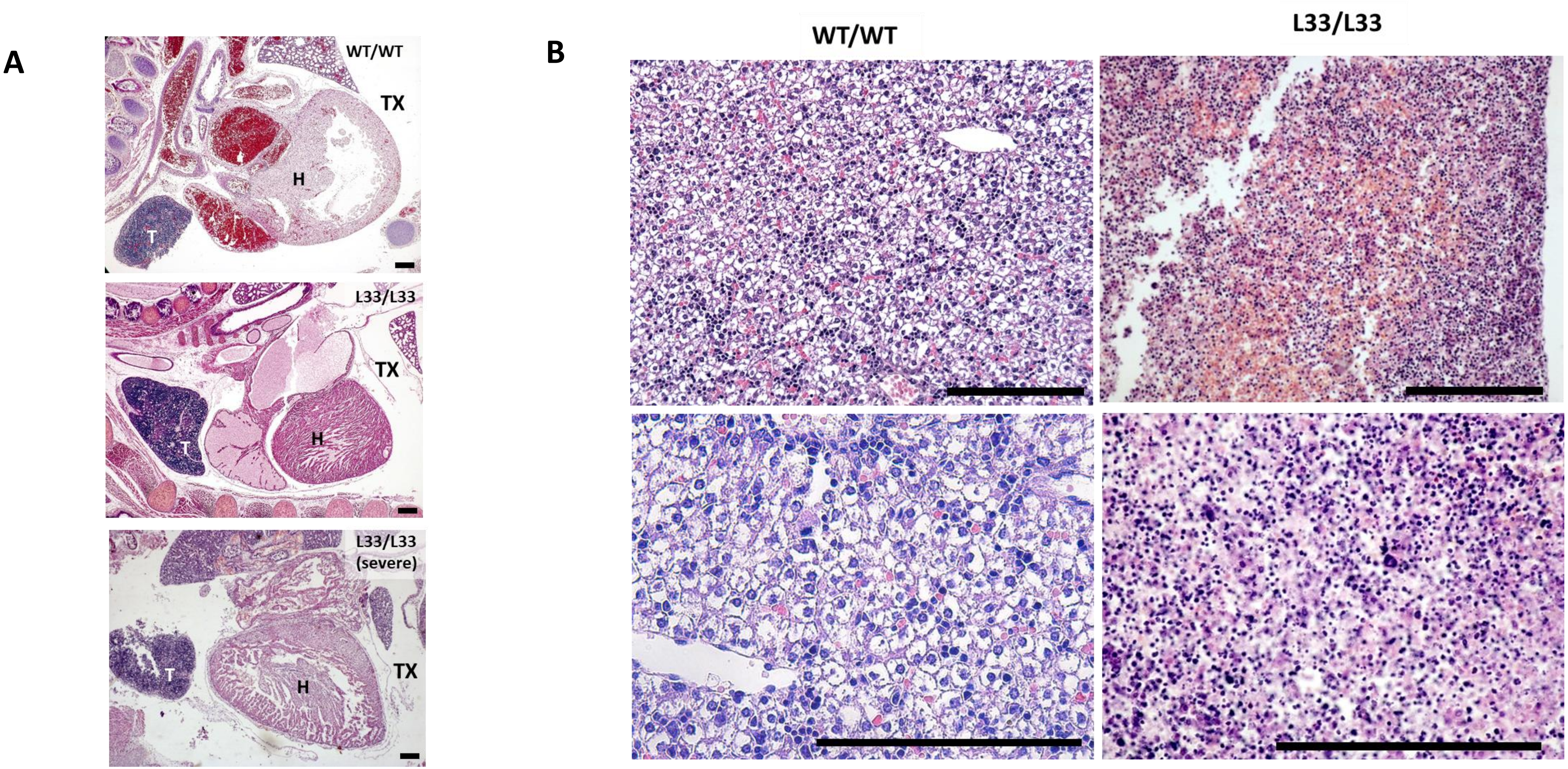


**Supplementary Figure** S2. Hematoxylin and eosin staining of the heart (A) and liver (B) from an E18.5D embryo of the L33 line with a severe phenotype, and the corresponding WT controls. **A)** Hematoxylin and eosin staining of the thoracic region of E18.5D embryos from the L33 line. Wild-type (above) and L33/L33 mice (mild phenotype, middle; severe phenotype, below). Observe the non-functional heart from the 33/33 embryo with a severe phenotype, showing thickened walls and an absence of blood. (TX: thoracic cavity; H: heart; T: thymus). **B)** Livers. Observe the disrupted parenchymal architecture, with edema and haemorrhage between hepatocytes, and numerous apoptotic bodies in the L33 liver. Scale bar: 100 µm

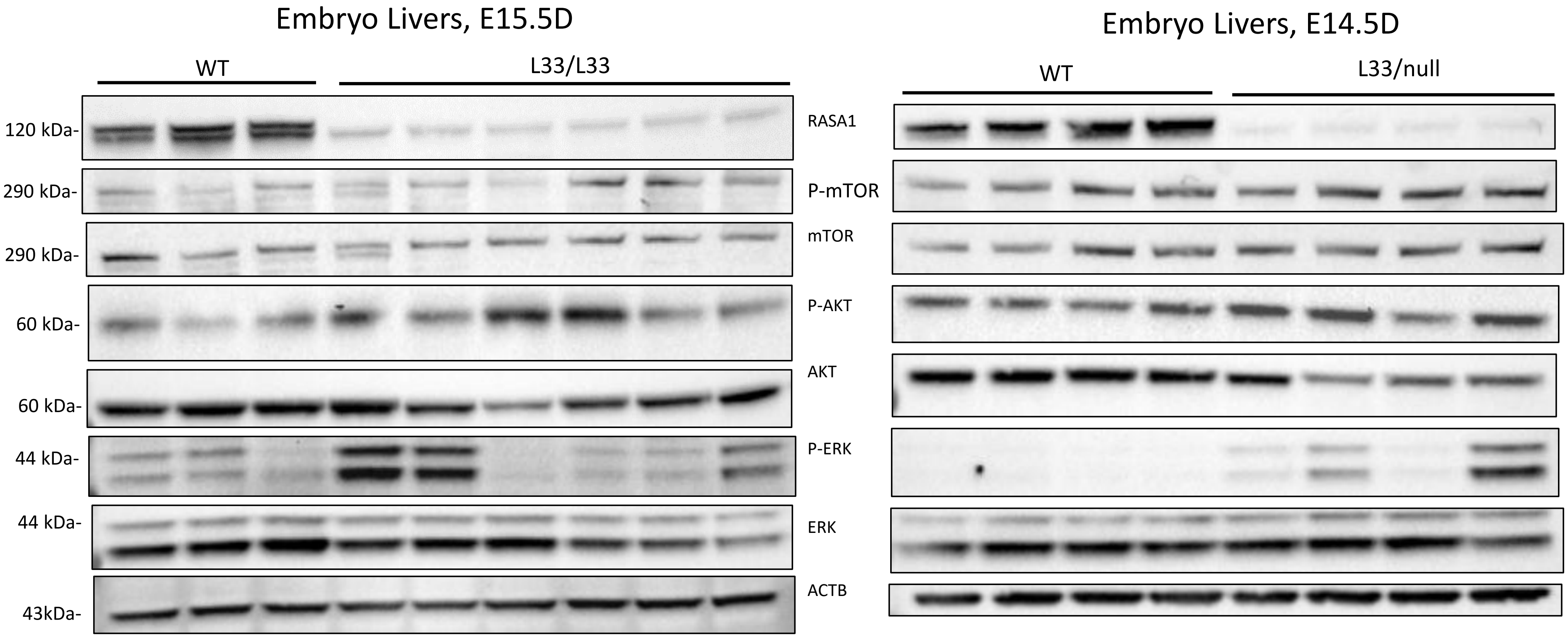


**Supplementary Figure S3.** Western blots using embryo liver extracts showing activation of Rasa1 downstream molecules in WT embryos vs. embryos bearing two copies (L33/L33, left) or one copy (L33/null, right) of the L33 allele. Observe sporadic increase of phospho-Erk in some but not all livers.

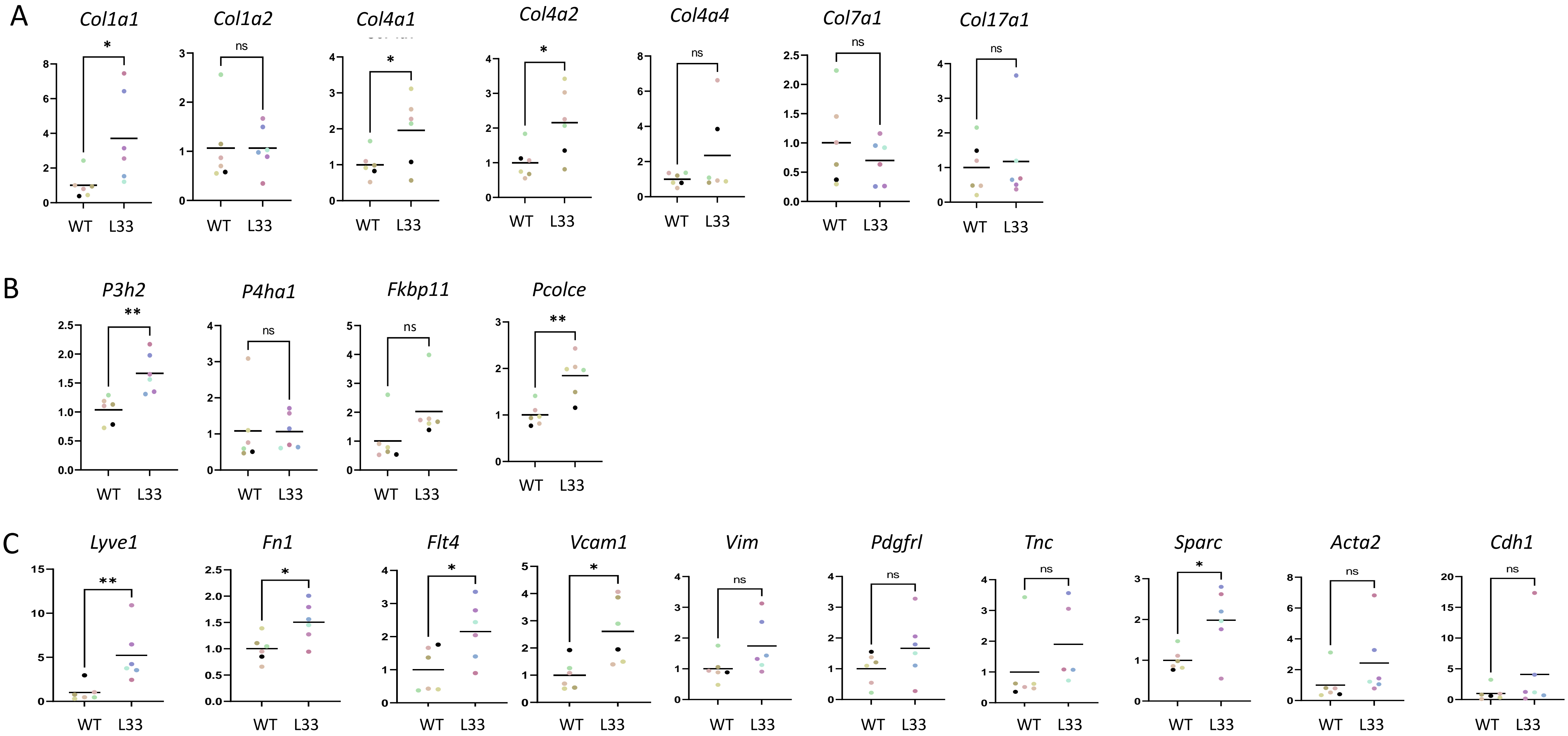


**Supplementary Figure S4.** Validation by qPCR of genes found upregulated by RNAseq in L33 livers. RNAs from 6 WT and 6 L33 samples were reverse transcribed and tested by qPCR using specific primers. **A)** Collagen genes; **B)** Collagen-processing genes; **C)** Other genes (related to lymphangiogenesis, angiogenesis, extracellular matrix and adhesion). In all cases, values are normalized to the mean of controls. Horizontal bars indicate mean values. *: pval<0.05; **: pval<0.01 (unpaired t-test).

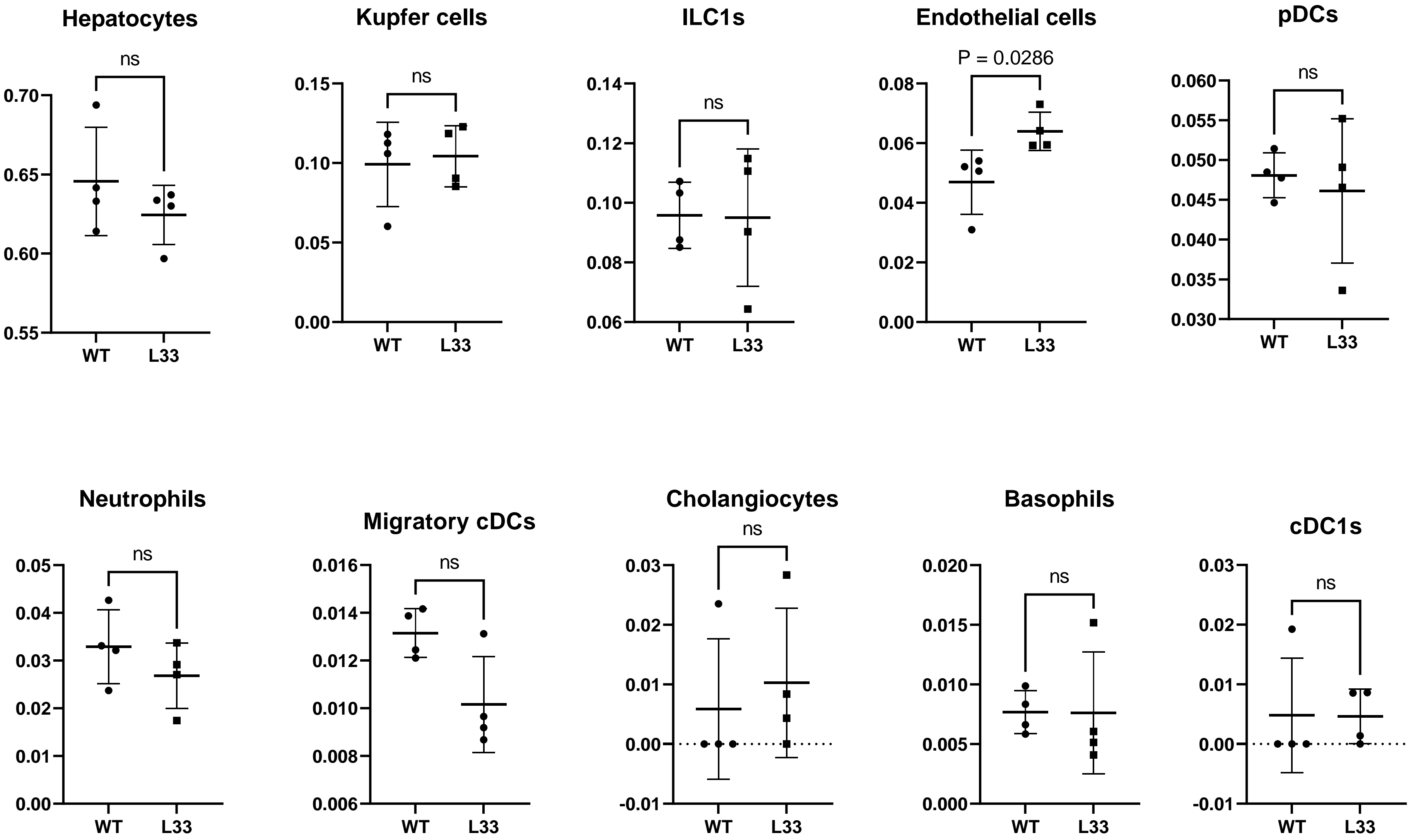



**Supplementary Figure S5.** Cellular deconvolution from liver RNAseq data using CIBERSORTX. Each dot represents a RNAseq sample. For each cell type, the proportion of cells in each sample is shown in the Y-axis (as fractions of 1). Graphs are arranged according to descending number of cells. Note that cell types with low representation are not included

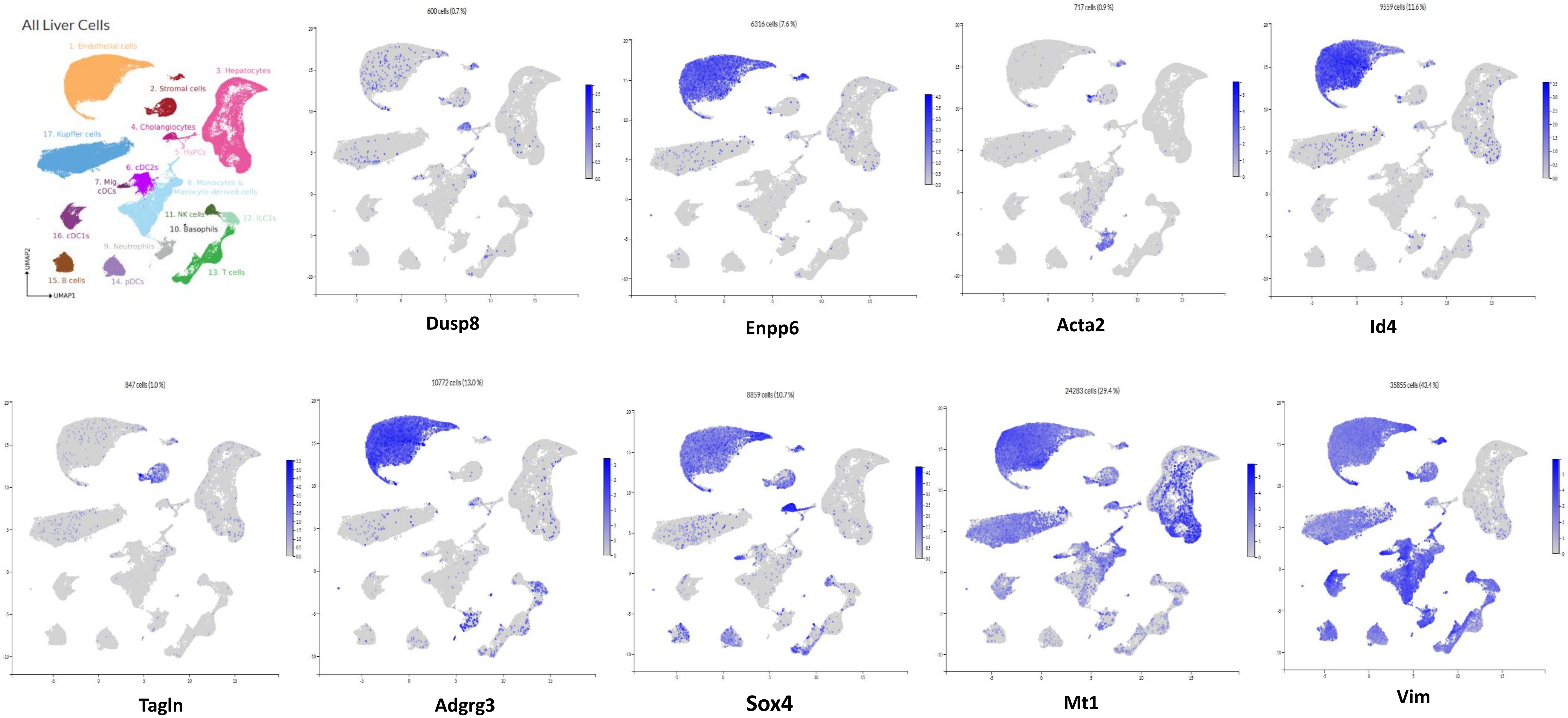


**Supplementary Figure S6**. Examples of the liver cell type expression of some of the most upregulated genes in L33 homozygous livers. Cell type expression of each gene was extracted from the LiverCellAtlas (Liver Cell Atlas. VIB-UGent Centre for Inflammation Research, Consulted Oct 3, 2025). Gene expression values are shown in Supplementary Table 1. Observe that most genes are expressed mainly in endothelial cells.

### Supplementary Figure S7

| GeneSet | NES | NOM p-val | FDR q-val | FWER p-val |
| --- | --- | --- | --- | --- |
| TOP LEC | 2.80 | 0.000 | 0.000 | 0.000 |
| LIVER LARGE ARTERY | 2.48 | 0.000 | 0.000 | 0.000 |
| TRAD. LIVER ARTERY | 2.45 | 0.000 | 0.000 | 0.000 |
| TRAD. LIVER CAPILLARY | 2.41 | 0.000 | 0.000 | 0.000 |
| LIVER VEIN | 2.40 | 0.000 | 0.000 | 0.000 |
| LIVER CAPILLARY | 2.39 | 0.000 | 0.000 | 0.000 |
| TOP BEC | 2.38 | 0.000 | 0.000 | 0.000 |
| TRAD. VEIN | 2.25 | 0.000 | 0.000 | 0.000 |
| LIVER LYMPHATIC | 2.24 | 0.000 | 0.000 | 0.000 |
| LIVER CAPILLARY ARTERIAL | 2.20 | 0.000 | 0.000 | 0.000 |
| TRAD. LYMPHATIC | 2.12 | 0.000 | 0.000 | 0.000 |
| LIVER EC | 2.04 | 0.000 | 0.000 | 0.000 |
| LIVER CAPILLARY VENOUS | 2.02 | 0.000 | 0.000 | 0.000 |
| LIVER PROLIFERATING | 1.57 | 0.013 | 0.017 | 0.232 |

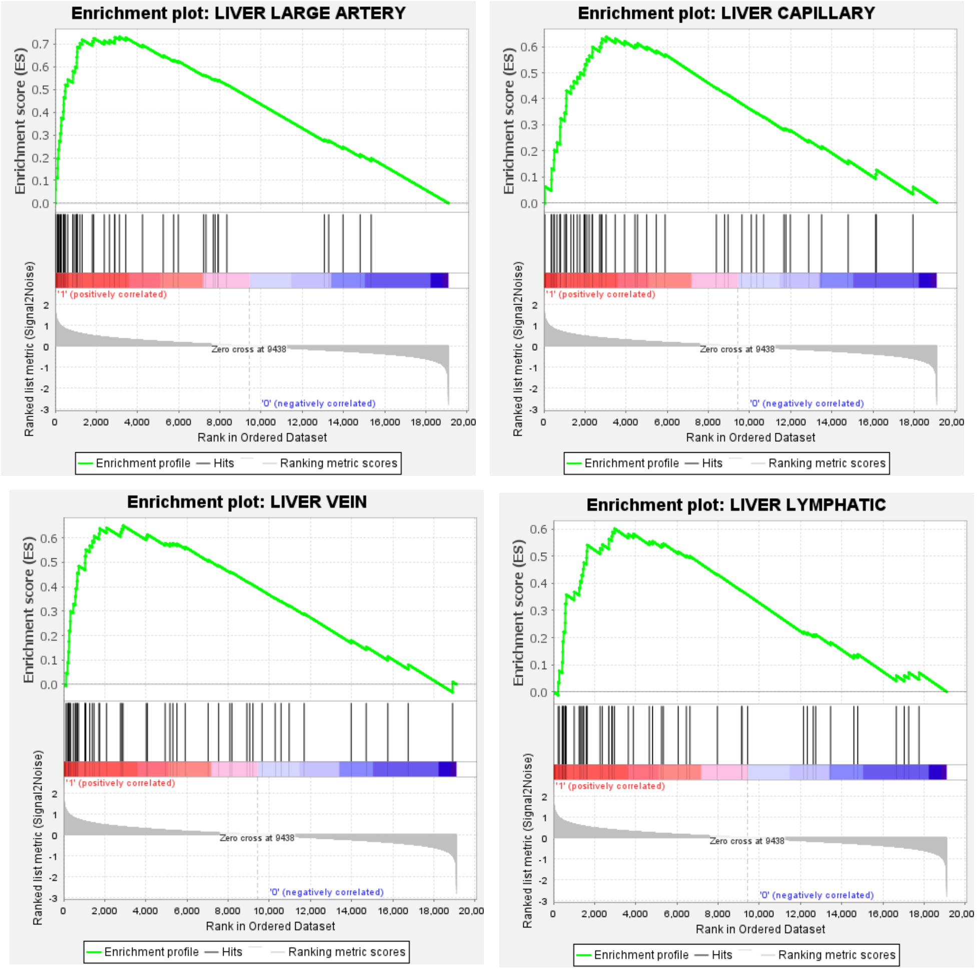


**Supplementary Figure S7.** GSEA analysis of endothelial gene signature sets in L33 mice livers. Signatures from all liver-specific and general genesets from Kalucka et al (2020) were used, only those significant (FWER p-val<0.25) are shown in the table. Normalized enrichment score (NES) and false discovery rate (FDR) q-value are provided. Liver-specific endothelial signatures are shown in the figures.

| | | Liver RNAseq results | | | | Liver Cell Atlas | |
|---|---|---|---|---|---|---|---|
| **SYMBOL** | **GENENAME** | **Base mean** | **log2(FC)** | **P-value** | **P-adj** | **Main Liver Cell Type** | **% Cells expressing** |
| Tox2 | TOX high mobility group box family member 2 | 17,839 | 3,2207 | 0,00074 | 0,0485 | Endothelial | 2,90% |
| Dusp8 | dual specificity phosphatase 8 | 109,459 | 2,8097 | 1,99E-05 | 0,0050 | Cholangio | 0,70% |
| Enpp6 | ectonucleotide pyrophosphatase/phosphodiesterase 6 | 102,143 | 2,5987 | 6,80E-06 | 0,0023 | Endothelial | 7,60% |
| Ush1g | USH1 protein network component sans | 23,110 | 2,5233 | 5,32E-05 | 0,0100 | Endothelial | 1,90% |
| Tceanc2 | transcription elongation factor A (SII) N-terminal and central domain containing 2 | 293,197 | 2,2486 | 0,00054 | 0,0422 | Ubiquitous | 10,10% |
| Col4a3 | collagen, type IV, alpha 3 | 104,881 | 2,2110 | 0,00057 | 0,0435 | Stromal/Cholangio/Endothelial | 1% |
| Col1a1 | collagen, type I, alpha 1 | 299,592 | 2,1907 | 1,32E-05 | 0,0037 | Stromal | 0,90% |
| Acta2 | actin alpha 2, smooth muscle, aorta | 277,926 | 2,0183 | 4,58E-06 | 0,0017 | Neutrophil, stromal | 0,90% |
| Cx3cr1 | C-X3-C motif chemokine receptor 1 | 70,781 | 1,9705 | 0,00050 | 0,0403 | Monocytes | 7,60% |
| Amz1 | archaelysin family metallopeptidase 1 | 39,804 | 1,9509 | 0,00060 | 0,0438 | Immune cells | 4,80% |
| Id4 | inhibitor of DNA binding 4 | 93,74 | 1,8986 | 0,00025 | 0,0277 | Endothelial | 11,60% |
| Adamtsl1 | ADAMTS-like 1 | 29,28 | 1,8888 | 0,00016 | 0,0211 | Stromal/Cholangio/Endothelial | 2,20% |
| Tagln | transgelin | 190,54 | 1,8507 | 0,00069 | 0,0468 | Cholangio | 1% |
| Col8a1 | collagen, type VIII, alpha 1 | 35,20 | 1,8479 | 0,00058 | 0,0438 | Endo/Stromal | 0,70% |
| Lepr | leptin receptor | 173,78 | 1,8457 | 0,00051 | 0,0405 | Mostly endothelial | 6,70% |
| 5330417C22Rik | NA | 203,25 | 1,8242 | 0,00012 | 0,0173 | Cholangio/HsPCs | 1,40% |
| Adgrg3 | adhesion G protein-coupled receptor G3 | 163,78 | 1,7626 | 9,74E-05 | 0,0149 | Endothelial | 13% |
| Slpi | secretory leukocyte peptidase inhibitor | 111,80 | 1,7428 | 0,00013 | 0,0188 | Immune cells | 6,70% |
| Col4a4 | collagen, type IV, alpha 4 | 58,34 | 1,7389 | 0,00068 | 0,0468 | Stromal/Cholangio | 1,50% |
| Abi2 | abl interactor 2 | 57,60 | 1,7266 | 1,02E-06 | 0,0005 | Endothelial/Stromal | 12,70% |
| Mt1 | metallothionein 1 | 4264,31 | 1,7091 | 0,00046 | 0,0396 | Endothelial/hepatocytes/many others | 29,40% |
| Epb41l4a | erythrocyte membrane protein band 4.1 like 4a | 34,33 | 1,6696 | 0,00036 | 0,0352 | Cholangio/HsPCs/stromal | 1,70% |
| Sh3tc2 | SH3 domain and tetratricopeptide repeats 2 | 46,52 | 1,6684 | 0,00018 | 0,0222 | Endothelial/stromal | 3,10% |
| Cyp2a4 | cytochrome P450, family 2, subfamily a, polypeptide 4 | 49628,30 | 1,6573 | 9,38E-06 | 0,0030 | Hepatocytes | 2,70% |
| Galnt15 | polypeptide N-acetylgalactosaminyltransferase 15 | 183,30 | 1,6481 | 2,96E-07 | 0,0002 | Endothelial | 2,60% |
| Col5a2 | collagen, type V, alpha 2 | 163,15 | 1,5976 | 1,73E-05 | 0,0045 | Endothelial/Stromal | 5,20% |
| Ccr3 | C-C motif chemokine receptor 3 | 166,06 | 1,5725 | 0,00019 | 0,0232 | Kupfer | 1,20% |
| Sox4 | SRY (sex determining region Y)-box 4 | 101,14 | 1,5662 | 6,12E-06 | 0,0021 | Endothelial/Cholangio/Stromal | 10,70% |
| Mcam | melanoma cell adhesion molecule | 250,16 | 1,5533 | 7,76E-09 | 5,63E-06 | Endothelial | 12% |
| Mthfd1l | methylenetetrahydrofolate dehydrogenase (NADP+ dependent) 1-like | 136,32 | 1,5345 | 2,21E-10 | 2,94E-07 | All | 4,70% |
| Vim | vimentin | 1108,02 | 1,2812 | 8,73E-05 | 0,0139 | Many, not hepatocytes | 43,40% |

**Supplementary Table SI.** Main liver cell type expression of the 30 genes most upregulated in L33/L33 mice livers (RNAseq). Genes are ranked by foldchange. Only genes with adjusted p-value <0.05 and expressed in more than 0.5% of liver cells, as defined by the Liver Cell Atlas, are shown. (Liver Cell Atlas, VIB-UGent Centre for Inflammation Research. https://www.livercellatlas.org/, consulted Oct 3, 2025).

| **Antibodies for Western Blot** | **Vendor** | **Cat #** | **Clone** | **Species** | **Dilution** |
| --- | --- | --- | --- | --- | --- |
| Rasa1 | SantaCruz | sc-63 | B4F8 | Mouse | 1/200 |
| Rasa1 | Abcam | Ab40677 | EP536Y | Rabbit | 1/1000 |
| Rasa1 | Abcam | Ab308530 | 13/RasGAP | Mouse | 1/1000 |
| p190-A RhoGAP | Cell Signaling | 12164 | D8Q6C | Rabbit | 1/1000 |
| Actin | Abcam | ab6276 | AC-15 | Mouse | 1/10000 |
| Phospho-Akt (Ser473) | Cell Signaling | 4060 | D9E | Rabbit | 1(500 |
| AKT | Abcam | ab32038 | E45 | Rabbit | 1/1000 |
| Phospho-p44/42 MAPK (Erk1/2) (Thr202/Tyr204) | Cell Signaling | 4370 | D13.14.4E | Rabbit | 1/1000 |
| p44/42 MAPK (Erk1/2) | Cell Signaling | 4696 | L34F12 | Mouse | 1/500 |
| Phospho-S6 Ribosomal Protein (Ser235/236) | Cell Signaling | 2211 | - | Rabbit | 1/1000 |
| S6 Ribosomal Protein | Cell Signaling | 2317 | 54D2 | Mouse | 1/1000 |
| Phospho-mTOR (Ser2448) Antibody #2971 | Cell Signaling | 2971 | - | Rabbit | 1/500 |
| mTOR | Abcam | ab32028 | Y391 | Rabbit | 1/1000 |

| **Antibodies for Immunohistochemistry** | **Vendor** | **Cat #** | **Clone** | **Species** | **Dilution** | **Ag retrieval** |
| --- | --- | --- | --- | --- | --- | --- |
| Lyve1 | Abcam | ab14917 | - | Rabbit | 1/500 | citrate |
| K19 | Abcam | ab15463 | - | Rabbit | 1/100 | citrate |
| PDPN | Gift from M. Quintanilla (IIB, Madrid) | | PA2.26 | Rat | 1/100 | citrate |
| ACTA2 (Sma) | SIGMA C-6198 | C-6198 | 1A4 | Mouse | 1/2000 | citrate |
| Cleaved Caspase-3 (Asp175) | Cell Signaling | 9661 | - | Rabbit | 1/500 | citrate |
| Phospho-ERK | Cell Signaling | 4370 | D13.14.4E | Rabbit | 1/300 | citrate |
| Fibronectin | Thermo | MS-1351-P1 | FBN11 | Mouse | 1/200 | citrate |
| Vimentin | Abcam | ab92547 | EPR3776 | Rabbit | 1/1000 | citrate |

| **Antibodies for Immunofluorescence** | **Vendor** | **Cat #** | **Clon** | **Species** | **Dilution** | **Notes** |
| --- | --- | --- | --- | --- | --- | --- |
| ACTA2 (Sma) | SIGMA C-6198 | C-6198 | 1A4 | Mouse | 1/2000 | Cy3-conjugated |

| **Secondary Antibodies** | **Vendor** | **Cat #** | **Clon** | **Species** | **Dilution** | **Use** |
| --- | --- | --- | --- | --- | --- | --- |
| Mouse peroxidase | Jackson | 715-035-151 | | Donkey | 1/100000 | WB |
| Rabbit peroxidase | Jackson | 711-035-152 | | Donkey | 1/100000 | WB |
| Mouse Biotin | Jackson | 715-065-151 | | Donkey | 1/4000 | IHC |
| Rabbit Biotin | Jackson | 711-065-152 | | Donkey | 1/4000 | IHC |
| Rat Biotin | Jackson | 712-065-153 | | Donkey | 1/4000 | IHC |

**Supplementary Table SII.** Antibodies used in this study.

| **CRISPR Guides** | |
|---|---|
| G1 | CCGGGCGGCAGGGTAGCTAGAGG |
| G2 | CGCCGGGGCCCGCCGTCGCAGGG |

| **Primers for DNA** | **Forward** | **Reverse** | **Amplicon size** |
|---|---|---|---|
| Rasa1 (Genotyping) | AGCGTAGCCAGGAAGTTTGG | GGAGTCACCTTCATCCACGG | 762 bp |
| Rasa1 (3') | AGAGGCTCCGAGACTGACTT | GTGCCTACGACATGACCACT | 78 bp |
| Rasa1 (5') | GGAGAGCGGGCTTCAACA | TGCCGAGTAGGCGCT | 110 bp |

| **Primers for RT-qPCR** | **Forward** | **Reverse** |
|---|---|---|
| *Col1a1* | CAGGCTGGTGTGATGGGATT | AAACCTCTCTCGCCTCTTGC |
| *Col1a2* | AGTCGATGGCTGCTCCAAAA | GCAATGTCAAGGAACGGCAG |
| *Col4a1* | CAAAGGCTCTCCGGGTTCAA | GCCGATGTCTCCACGACTAC |
| *Col4a2* | CCCGGATCTGTACAAGGGTG | CGCCTTTTGAGATTACGCCG |
| *Col4a4* | CTGGGGAGAGGAACACGGTC | GTGTCCTGTTAGAATCTGGGGA |
| *Col7a1* | CTGCTGGCATCAAGGTGTCG | CCGGTAGGAAGCTGCCAGAA |
| *Col17a1* | CTCTCATCATACTTGCACACCGC | TGGACAGAGCTGCTGAGACAC |
| *mP3H2* | TTCACGCCATGAGGGTTCTC | TGCTAAAACCGTGACTGCCT |
| *mP4ha1* | GAGGGTATCAAAATGACTCCCCG | ATAATCCGGGGCTTGTCCCA |
| *Fkbp11* | TTTGCTCCTACCACTCCAGC | GGGCTGCACCAGGGTCT |
| *Pcolce* | TCTGGACAATTACGGTGCCC | CAGCAAAGACCTCCAGAGCA |
| *Lyve1* | CCACAACTCATCCGACACCT | TCTGTTGCGGGTGTTTGAGT |
| *Fn1* | GGCCACCATTACTGGTCTGG | GGAAGGGTAACCAGTTGGGG |
| *Flt4* | CGGGCTACCTGTCCATCATC | CCTAGGACTCTCCCGAGGTG |
| *Vcam1* | CTGAAGGTCAGGAAAAGCCAGA | GCTGCTTTCTGGGCTGAAGTC |
| *Vim* | CCAACCTTTTCTTCCCTGAAC | TTGAGTGGGTGTCAACCAGA |
| *Pdgfrl* | CTTTCCTGGGCAGAAGGACG | TAGCCCGCATCAATGGTCTC |
| *Tnc* | CACGGCTACCACAGAGGC | GATGCCGTCCAGGAAACTGT |
| *Sparc* | GTGGAAATGGGAGAATTTGAGGA | CTCACACACCTTGCCATGTTT |
| *Acta2* | GTCCCAGACATCAGGGAGTAA | TCGGATACTTCAGCGTCAGGA |
| *Cdh1* | ATCCTCGCCCTGCTGATT | ACCACCGTTCTCCTCCGTA |
| *Rasa1* | GAGAAAAATTACTCTATCCAGTTGCAC | GGCTCGTACACGCCTTCTAT |
| *Tbp* | CCAATGACTCCTATGACCCCTA | CAGCCAAGATTCACGGTAGAT |
| *Actb* | CTAAGGCCAACCGTGAAAAG | ACCAGAGGCATACAGGGACA |

**Supplementary Table SIII.** Oligonucleotides used in this study. **CRISPR guides**: crRNA sequences for Rasa1. Underlined nucleotides correspond to PAM sequences. **Primers for DNA:** primers used for genotyping.
